# Scalable and accurate verification of molecular knowledge with decision models

**DOI:** 10.64898/2026.12.04.771340

**Authors:** Francesco Carli, Jonathan Schaul, Lun Ai, Benjamin M. Gyori, Aurelien Dugourd, Julio Saez-Rodriguez

**Affiliations:** European Bioinformatics Institute (EMBL-EBI), European Molecular Biology Laboratory, Hinxton, UK; Open Targets, European Molecular Biology Laboratory, Hinxton, UK; Heidelberg University, Faculty of Medicine Heidelberg, Institute for Computational Biomedicine, Heidelberg, Germany; Khoury College of Computer Sciences, Northeastern University, Boston, MA, USA; Department of Bioengineering, Northeastern University, Boston, MA, USA

## Abstract

Curated molecular databases underpin biological research, but verifying records against papers at scale is slow and costly. Across 1,811 statements, a decision model returning probabilities matched frontier language models while running 17–31 times faster at 87–469 times lower cost, gave better-calibrated confidence, and flagged unsupported text-mined interactions. Calibrated decision models can systematically audit and expand prior knowledge.

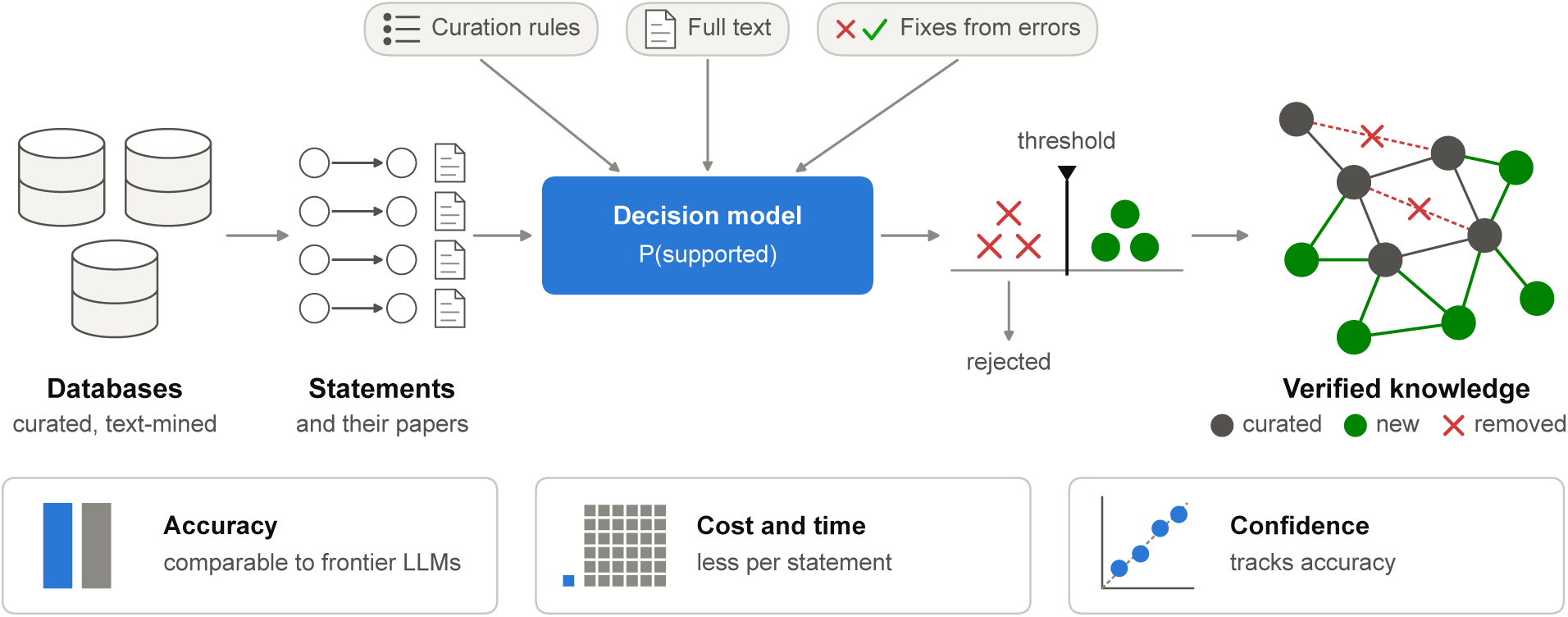

---

Curated biological resources^1–4^ hold statements that curators have extracted from papers, and they grow only as fast as curators can read. Text mining is faster, but much of what it extracts is wrong^5^. A cascade, long proposed for both curation^6^ and language models^7^, could join the two: text mining proposes interactions, a model reads the evidence for each, and curators see only what the model cannot settle. Such a model must agree with curators, be cheap enough for millions of interactions, and say how likely each verdict is to be correct. Large language models can do this, but they are held back by their cost and their propensity to overstate their confidence^8^ (Supplementary Note 1).

Here we show that a decision model^9^, a language model that returns a probability for each allowed answer instead of free text, meets the three needs of accuracy, cost, and confidence. We applied the decision model GLiDE^10^ to a benchmark set of statements such as “PIM1 phosphorylates SKP2, which increases its activity”, along with their cited papers. For each statement, it returned the probability that the paper supports it. We classified the statement as supported when the returned probability was at least 0.5 (Supplementary Fig. 1a; stricter thresholds in Supplementary Note 6). Our results are not specific to GLiDE: two other decision models, mammoth-1 and pplx-decider-v1.1, gave similar results (Supplementary Notes 2 and 5).

**Figure 1:**
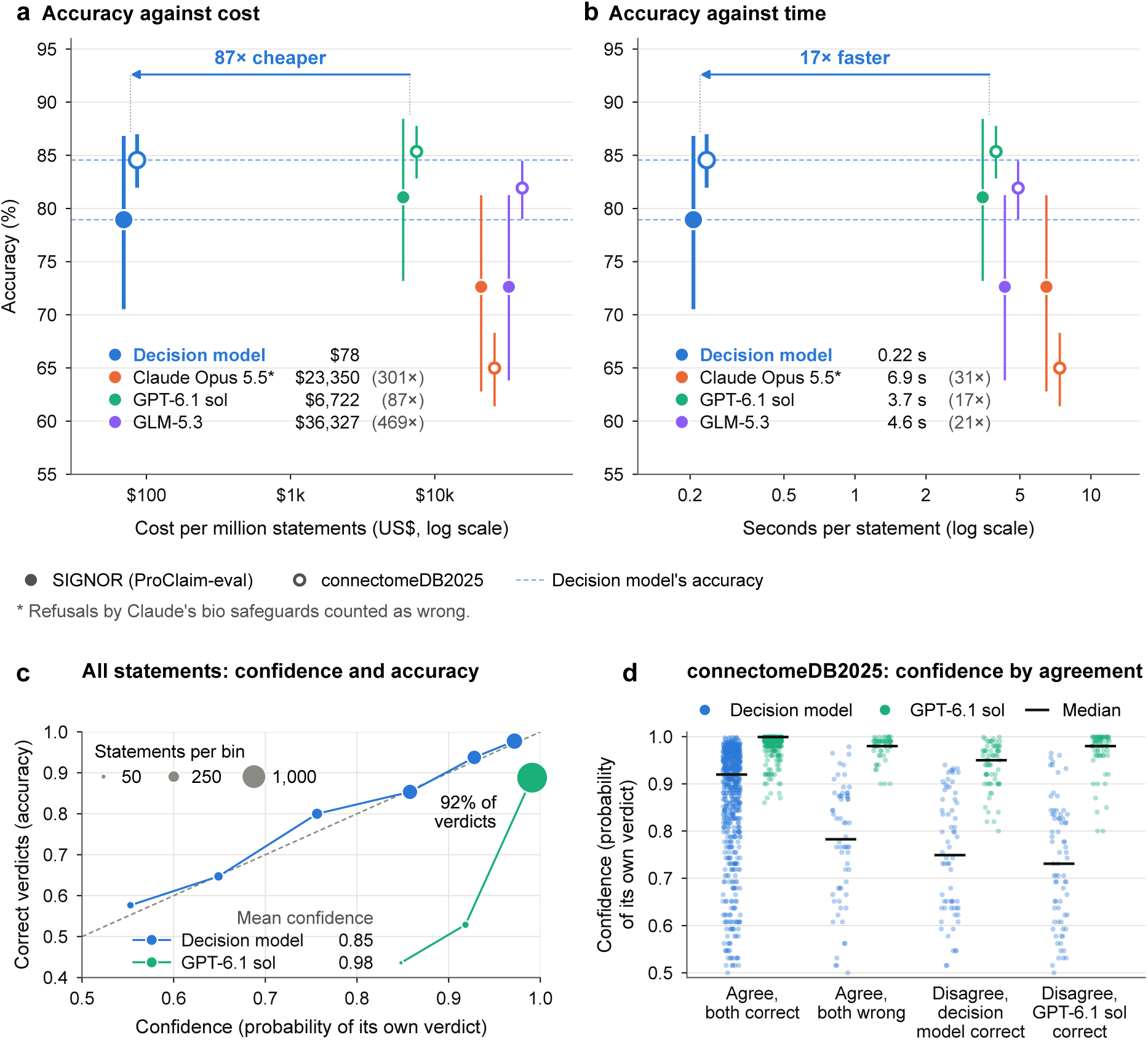
The decision model against three frontier language models. **a,b**, Accuracy against cost per million statements at list prices (**a**) and median time per statement (**b**); bars, 95% confidence intervals; unanswered statements count as wrong. **c**, Share of correct verdicts at each confidence; a calibrated model follows the dashed line. **d**, Confidence of single verdicts, by whether the two models agreed and were correct.

To measure agreement with curators, we used two re-curation efforts in which experts accepted or rejected existing statements (Methods, section 1). ConnectomeDB2025^3^, which re-curates the ligand–receptor pairs of six earlier collections, provided 437 accepted and 437 rejected statements. ProClaim-eval^11^, which re-curates a subset of SIGNOR^1^, provided 95 statements of causal molecular interactions. The decision model was correct about as often as the most accurate of three frontier language models, GPT-6.1 sol: on 78.9% against 81.1% of the SIGNOR statements, and on 84.6% against 85.4% of the connectomeDB2025 statements (Fig. 1a). Claude Opus 5.5 and GLM-5.3 were correct less often (72.6% each on SIGNOR; 65.0% and 81.9% on connectomeDB2025), in part because they left statements unanswered, which we count as errors (Supplementary Note 4).

The decision model was also far cheaper and faster. At API list prices, checking a million statements would cost US$78 with the decision model and US$6,722 with GPT-6.1 sol, the cheapest of the three language models (Fig. 1a). With requests sent one at a time, the decision model took 0.22 seconds per statement, while the next best competitor, GPT-6.1 sol, took 3.7 seconds (Fig. 1b).

Next, we evaluated the models’ calibration, that is, the agreement between a model’s accuracy and its stated confidence (e.g. of the verdicts it gives with a confidence of 0.9, nine in ten should be correct). This is a critical property of models in this context to point human curators at truly ambiguous cases. GPT-6.1 sol was mostly highly confident: over 1,811 statements (Methods, section 7), it gave 92% of its verdicts a confidence of at least 0.95, but only 89% of them were correct (Fig. 1c). Its confidence stayed high even where it was wrong (Fig. 1d). The decision model’s confidence was better calibrated: 98% of its verdicts with a confidence of at least 0.95 were correct (Supplementary Note 5).

The decision model’s accuracy depended on how we prompted it. Each resource has curation rules that define which statements its curators accept and which they reject. Adding them to the prompt, along with the text that states the question, raised accuracy on connectomeDB2025 from 81.1% to 84.2% and on SIGNOR from 71.6% to 75.8% (Fig. 2a). Claude Opus 5.5 then reviewed the decision model’s errors on training statements and wrote fixes, which we added to the prompt. We kept a fix only if it raised accuracy on validation statements that the language model had not read (Methods, section 5). The fix raised accuracy on SIGNOR from 75.8% to 78.9%, the accuracy reported above (Supplementary Note 7).

What the decision model was given to read mattered too. Combined with a retrieval model^12^ extracting the most relevant passages from each open-access full text, the decision model read less than half as much, and its accuracy changed by no more than 0.3 points (Fig. 2b; Methods, section 2.1). Access to the abstract alone, however, limited the model’s accuracy. On 329 statements whose papers have an open-access full text, the decision model was correct on 76% from the abstract alone against 86% with the paper (Fig. 2c; Supplementary Note 9).

Finally, to illustrate a real curation cascade, we used the decision model on interactions from INDRA^13^, a text-mining resource. INDRA provides a belief score that estimates how likely each interaction is to be correct^14^, learned from features including how often an interaction was extracted by different systems. In contrast, the decision model’s confidence is based directly on whether the interaction is judged to be consistent with the paper it is extracted from (Supplementary Note 10). For ten randomly drawn genes and phospholamban, a case study gene (Supplementary Note 12), we selected, for each gene, the 50 interactions with the highest belief scores among those not listed in OmniPath^15^, a meta-database including over 200 resources (550 interactions in all). For 60 of these 550, a human expert judged whether the sentences support the interaction (Methods, section 9.5). We found that the decision model’s probability was more consistent with the expert judgement than the belief score (Fig. 2d-e; AUROC 0.95 vs 0.57).

Our evaluation has limitations: for SIGNOR, the experts of ProClaim-eval judged whether the literature as a whole supports each statement, not whether the paper that SIGNOR cites does, which is what the decision model was asked (Methods, section 1.2). More generally, accuracy here means agreement with curators, who may themselves err or disagree on complex statements, so part of what we count as error may not be the model’s. Determining consistency between an interaction and its corresponding statement is an important step toward scalable frameworks for evaluating the scientific veracity of molecular interactions.

At this accuracy and cost, a decision model could check every statement a resource holds and every interaction that text mining proposes, and directly point curators to the ambiguous cases. Moreover, this pipeline can run locally on broadly available GPU resources, thereby avoiding problems related to copyright, IP and sensitive data that stem from the use of cloud-based AI solutions. New sequencing technologies made each read far cheaper without sacrificing much quality, and so changed how much biologists could measure. We expect decision models to do the same for curation, thereby raising the quality of the molecular knowledge that research builds on.

**Figure 2:**
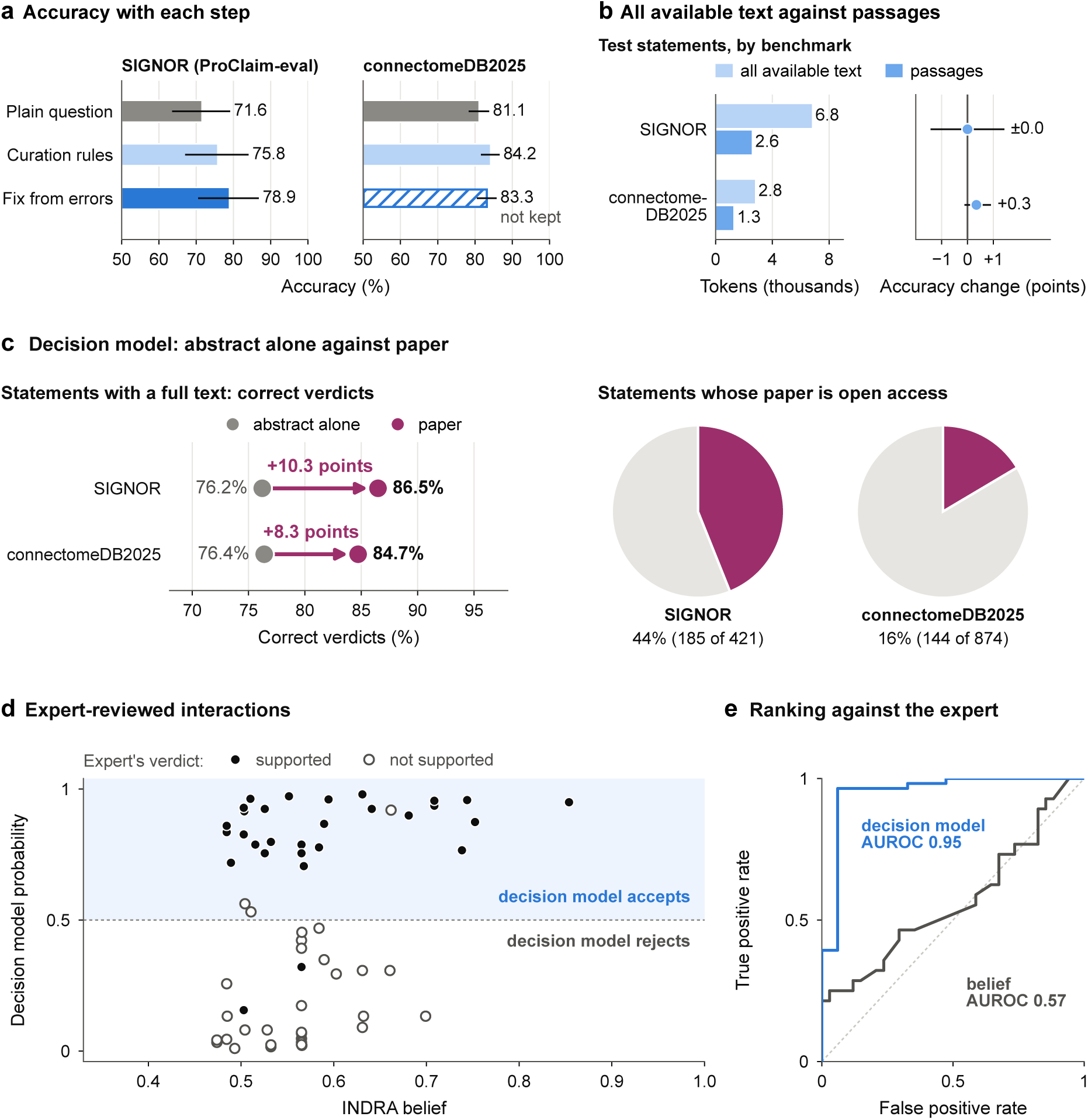
Raising the decision model’s accuracy, and checking text-mined interactions. **a**, Accuracy as curation rules and a fix learned from errors are added to the prompt; hatched bar, a fix tested but not kept. **b**, Text read (left) and accuracy change (right) with retrieved passages instead of all available text. **c**, Accuracy from the abstract alone and from the paper (left); share of statements with an open-access paper (right). **d**, Decision-model probability against INDRA belief for the interactions an expert judged. **e**, How well each score ranks them (ROC curves). Lines, 95% confidence intervals.

## Methods

### 1 Benchmarks

#### 1.1 SIGNOR benchmark with synthetic false statements

We built this benchmark from SIGNOR’s causal export of 4 November 2026 (Supplementary Note 3; Supplementary Fig. 2b,c). Each of its papers gives one true and one false statement. The true statement is a relation between two human proteins that a SIGNOR curator recorded from the paper, together with a sentence of evidence; a language model (Claude Sonnet 5.5) checked that the text a model is given, the paper’s title, abstract, and open-access full text, contains this evidence. The false statement, or decoy, is a realistic error that a second language model (Claude Opus 5.5) wrote from the same paper, so that it cannot be rejected without reading the paper; a model of another family (Gemini 4 Argon), not told that it was false, rejected decoys that the text supports or that are unrealistic. The benchmark has 613 training and 421 test papers, and no protein pair occurs in both halves.

The excluded records are the 886 relations outside the test papers that Claude Sonnet 5.5 or Claude Opus 5.5 found unsupported by their paper (Supplementary Table 11). Each became a statement as in the benchmark.

#### 1.2 ProClaim-eval, a re-curated subset of SIGNOR

The SIGNOR subset of ProClaim-eval^11^ has 101 statements of the form “A directly activates B”, from 65 SIGNOR records and 59 papers. Three experts in molecular or computational biology judged each record true or false, following a written guideline that includes a search of the literature, and the label is their majority vote, with disagreements adjudicated (35 records true, 30 false). We left out the 6 statements whose paper or protein pair is in our SIGNOR training half and kept the other 95 (37 true and 58 false, from 55 papers).

#### 1.3 connectomeDB2025

From connectomeDB2025^3^ we took interactions with exactly one PubMed ID. We accepted ones that connectomeDB2025 marks as supported by primary research and rejected ones with no primary support or no ligand–receptor pair (Supplementary Fig. 2a). A rejected interaction was excluded if connectomeDB2025 accepts the same ligand–receptor pair in another paper, and no paper contributes both accepted and rejected interactions. We divided the statements into a training and a test half so that no paper and no protein pair, in either order, occurs in both halves or in the connectomeDB subset of ProClaim-eval^11^.

#### 1.4 Training and validation sets

We divided the training half of each benchmark into five folds of about equal size, keeping in one fold the statements from the same paper and those with the same protein pair, in either order. Folds 1–3 are the training set and folds 4–5 the validation set (Supplementary Fig. 1c). On SIGNOR, only the true statements’ pairs were kept together, as a decoy takes the fold of its paper, so 6 pairs occur in two folds, 4 of them in both sets.

### 2 Statements and evidence

Each statement is one sentence built from a template. A SIGNOR statement names two proteins, a mechanism, and an effect (“A phosphorylates B, which increases its activity”) or, for a relation of expression, reads “A increases the expression of B”. A connectomeDB2025 statement reads “L as ligand directly interacts extracellularly with R as receptor”. The evidence for a statement is the title and abstract of its paper’s PubMed record and, where the paper has an open-access full text in Europe PMC with a body of at least 500 words, that body and the legends of its figures and tables (43% of SIGNOR and 17% of connectomeDB2025 training statements). The body excludes back matter, figures, tables, and citation markers, and is cut at the end where the evidence would exceed 120,000 characters (one training statement).

#### 2.1 MedCPT passages

For a statement whose paper has a full text, we replaced the body and legends with the passages most relevant to the statement. We split each paragraph and legend into sentences and formed a window from each sentence, the one before it, and the one after it. The MedCPT cross-encoder^12^ scored each window against a query: the statement followed by up to five other names of each protein. We took windows from the highest score down, skipping any that would bring the total over 2,000 tokens as the decision model counts them, and gave the chosen sentences in the order of the paper, each group of consecutive sentences headed by its section title or its legend’s position.

### 3 Decision model and serving

The decision model is GLiDE v1.2 (fastino/GLiDE-27B, tag glide-v1.2, revision d199b6d, Fastino Community License)^10^, a 27-billion-parameter model. We chose it because, at the time of the experiments, it had the highest score of the open-weight decision models on the Artificial Analysis Decision Index^16^. A request holds named text fields and a yes/no or multiple-choice question; the model returns a probability for each answer and writes no text.

We ran the decision model with the inference code from its repository on NVIDIA H200 GPUs. The server rejects requests longer than 40,000 tokens, so the evidence is kept within 120,000 characters (section 2). The server scores up to 16 requests that arrive together, and the probability it returns for one request can depend slightly on the others scored with it. Scored again one at a time, 73% of the 7,904 probabilities of the training halves (every prompt of both benchmarks) were unchanged and none changed by more than 0.07; 18 verdicts changed (0.2%), all within 0.07 of the threshold, and no prompt’s accuracy moved by more than 0.2 points. Sent one at a time, 500 repeated requests returned identical probabilities. We stored each answer under its full request, so repeated requests return the stored answer.

#### 3.1 Other decision models

Two other open-weight decision models of 27 billion parameters take the same request: mammoth-1 (baselabs/mammoth-1, revision 61cec44, MIT and Apache-2.0 licences)^17^ and pplx-decider-v1.1 (perplexity-ai/pplx-decider-v1.1-27b, revision 14c9d90, Apache-2.0 licence)^18^. We ran them on the test halves of both benchmarks, with every prompt and in the abstract-alone run (Supplementary Note 9), using the same MedCPT passages and threshold as GLiDE.

The two models accept shorter requests than GLiDE (16,384 tokens for mammoth-1 and 8,192 for pplx-decider-v1.1, against 40,000). For longer requests, we cut the full text from the end until the request fit and, if needed, the legends too (Supplementary Note 2); with MedCPT passages or the abstract alone, the three models received identical requests.

### 4 Prompts

The plain question, “Does the paper support the claim: . . . ?”, is a yes/no question. The guideline and optimised prompts end in a choice between two answers. GLiDE’s probabilities take a limited set of values, so a score of exactly 0.5 occurs (36 of its 7,706 answers in the test run and the abstract-alone run). Supplementary Note 8 gives these prompts as the model receives them.

### 5 Self-improvement protocol

Claude Opus 5.5, run as an agent in Claude Code, built the optimised prompts by following a written protocol. The agent read the decision model’s errors and wrote fixes; a script ran every prompt, computed every statistic, and applied the keep and stop rules. In each round, the script ran the current prompt (at first, the guideline prompt) on MedCPT passages of the training set and tabulated its errors by properties of the statements, each with its abstract and the passages the prompt read. The agent was asked to pick the largest group of errors sharing one cause it could see in the texts and to write one fix: a sentence added after the curation rules. The script then compared the prompt with the fix against the current prompt on the validation set, which the agent never saw, and kept the fix if the one-sided 95% lower bound of the paired gain in accuracy was above zero (the 5th percentile of the bootstrap over papers described in section 7). The agent was told only whether the fix was kept, and the rounds stopped after three fixes in a row had failed this rule.

### 6 Comparison language models

Each language model received the same text as the decision model, followed by the question, its answers, and an instruction to reply in JSON with its verdict and then the probability that the statement is supported. A refusal, or a reply without a valid answer, gives no verdict. Our requests carried no tools and no system prompt.

Claude Opus 5.5 and GPT-6.1 sol were given the plain question and the optimised prompt, at reasoning effort xhigh and with an output limit of 64,000 tokens. GLM-5.3 was given the optimised prompt, and on ProClaim-eval also the plain question at temperature 0 and maximum reasoning effort, with the same output limit; a reply that reached the limit while the model was still reasoning has no verdict, and a reply cut off by the connection was sent again.

A statement that a model leaves without a verdict counts as wrong in every comparison of accuracy and at every threshold (a true statement as rejected, a false one as accepted), because scoring only the statements a model answers would compare the models on different statements, which need not be a random sample of the benchmark, and because a statement without a verdict is one left unchecked. In the main text and Fig. 1a,b, each language model is shown, on each set of statements, with the more accurate of its prompts.

### 7 Evaluation

Unless stated otherwise, intervals are 95% percentile intervals from 2,000 bootstrap resamples of papers, paired for differences. The test halves were used only for evaluation.

We analysed confidence over 1,811 statements, those of ProClaim-eval and of the two test halves. A model’s confidence in a verdict is the probability it gives that verdict: P(supported) for an accepted statement and 1−P(supported) for a rejected one. For calibration, we grouped verdicts by confidence into six bins with edges at 0.5, 0.6, 0.7, 0.8, 0.9, 0.95, and 1, and drew each bin with at least five verdicts at its mean confidence. A model’s calibration error is the expected calibration error^19^: the mean, over its verdicts, of the absolute difference between the accuracy and the mean confidence of the verdict’s bin; verdicts that go against the model’s own probability (confidence below 0.5) form a bin of their own. Statements a model leaves unanswered have no confidence and are excluded.

### 8 Cost and time

A statement’s cost is the tokens of its test request times the model’s list price on 10 November 2026, without batch or caching discounts. We report it per million statements (Fig. 1a; Supplementary Table 6). For the decision model the tokens are the input tokens our servers counted, at its maker’s API price of US$0.04 per million^20^. For the language models, we used the makers’ list prices per million input and output tokens, with reasoning billed as output: US$4 and US$20 for Claude Opus 5.5, US$2 and US$10 for GPT-6.1 sol (standard tier), and US$1.40 and US$4.40 for GLM-5.3. The input tokens of the requests Claude Opus 5.5 refused with the optimised prompt are those counted when the same requests were sent once more; with the plain question, they are estimated from the request’s length. Every model is costed and timed with the optimised prompt. In Fig. 1a,b, GPT-6.1 sol and Claude Opus 5.5 are shown on ProClaim-eval with the plain question, which reads the whole full text; with it, the two cost more over both test halves: US$9,900 and US$29,192 per million statements, against US$6,722 and US$23,350.

We timed each setting on statements of the test sets, sending requests built as in the test runs directly to the model, without the stored answers. The decision model ran on one local GPU; GPT-6.1 sol ran on Amazon Bedrock, Claude Opus 5.5 on Amazon Bedrock through the gateway, and GLM-5.3 on a server shared with other users. *Latency.* We sent a fixed random sample of 100 statements from each benchmark’s test half, the same for every model, one request at a time, in a new random order in each of three repeats. A statement’s time runs from sending its request to receiving the whole reply, including a reply left unanswered, and is its median over the repeats; a setting’s time is the median over the statements of both benchmarks together (Fig. 1b). A failed request was resent, and its time includes every attempt, except for two requests of GPT-6.1 sol whose failed attempt was not timed. *Capacity.* For the decision model on one NVIDIA H200 GPU, we sent the statements of each test set in a random order, with 16 requests always awaiting a reply, for 10 minutes or until every statement had been sent. Capacity is the number of statements whose reply arrived per hour, the median over three repeats, pooled over the two benchmarks. No setting counts the time to retrieve the passages. Supplementary Note 4 gives the decision model’s capacity.

### 9 Text-mined interactions

#### 9.1 Genes

We studied eleven genes: phospholamban (PLN), a case study (Supplementary Note 12), and ten genes drawn at random from the 2,945 other approved protein-coding genes that OmniPath pairs with at least 10 curated partners (genes or complexes; section 9.4): HOXA1, UCP3, AQP4, PCK2, MMP7, NKX6-1, JAK3, CXCL16, FOXC2, and IL31.

#### 9.2 Interactions and sentences

For each gene, we retrieved from the INDRA Discovery API all mechanistic interactions (INDRA statements) in which the gene takes part, with up to 100 pieces of evidence each (PLN on 29 October 2026, the ten other genes on 11 November 2026). We kept only text-mined evidence and, for each interaction, the first 10 sentences that INDRA lists, and counted each sentence once per interaction and reader. For each sentence, the curation question asks the decision model whether the sentence supports the interaction and, if not, which of INDRA’s curation error categories applies (wording in the repository; Supplementary Table 10).

#### 9.3 What the decision model is told about each name

A text-mining reader can link a name in a sentence to the wrong entity; REACH, for example, read “PLB” as PLN in a paper that uses PLB for palbociclib (Supplementary Fig. 13). With each sentence, the request to the decision model therefore also includes facts, found by code that matches names, about each entity in the interaction and the name that the sentence uses for it. *Paper facts* state what the entity is and whether the paper’s title, abstract, and MeSH indexing use the name for it; *similar papers* state how the 20 papers most similar to the paper, among those with INDRA evidence for the gene, define the name. The request adds that if the facts show that the paper uses the name for something else, the interaction is not supported. Supplementary Note 11 gives the details.

#### 9.4 Curated and new interactions

A gene’s partners are the other HGNC genes and FamPlex families in its interactions (158 to 823 per gene). We call a pair curated if OmniPath (retrieved on 11 November 2026) has it from a source other than text mining or prediction that cites a small-scale study for it, a paper cited for at most 20 pairs; OmniPath has 74,416 such pairs, with 352,326 citations of such studies. An interaction is curated if the gene forms a curated pair with one of its partners, and new if OmniPath does not list any of its partners with the gene at all. Interactions with a partner that is not a gene or a family, such as a chemical, are left out.

#### 9.5 Expert review

For each of the eleven genes, we took the 50 new interactions with the highest belief, breaking ties in the order of INDRA’s identifiers for the interactions. A domain expert reviewed two random samples of 30 of these 550: one from the 180 whose decision-model probability is below 0.5, and one from the other 370 (Supplementary Note 10 gives each sample by gene). The expert annotated whether the sentences support the interaction, with an optional comment. In the AUROCs and ROC curves for the expert’s answers (Fig. 2e), each interaction is weighted by the inverse of its sampling fraction (180/30 or 370/30), and 95% intervals come from 2,000 bootstrap resamples within each sample.

## Data availability

The data of this study are in the Decidome repository (https://github.com/saezlab/decidome), archived on Zenodo (https://doi.org/10.5281/zenodo.24830832): the benchmarks, every model’s answers and recorded replies, and the INDRA analysis with the expert’s verdicts. They derive from SIGNOR^2^, connectomeDB2025^3^, ProClaim-eval^11^, INDRA^14^, and OmniPath^15^; records derived from SIGNOR or connectomeDB2025 are under CC BY-NC 4.0, the others under CC BY 4.0. Paper texts and INDRA’s evidence sentences are not redistributed; the code retrieves them from their sources.

## Code availability

The code is in the same repository under the MIT licence, with every prompt as each model received it. It regenerates every number, table, and figure of this paper from the recorded answers, and can rebuild the benchmarks and run the models again. The decision model is the publicly released GLiDE v1.2 (fastino/GLiDE-27B, tag glide-v1.2).

## Acknowledgements

F.C. was supported by Open Targets (project OTAR3088, Automating Knowledge Extraction). J.S. was supported by the Landesinstitut für Bioinformatikinfrastruktur in Baden-Württemberg. We thank Pablo Rodríguez Mier, Christina Schmidt, and Ricardo O. Ramirez-Flores for their feedback on the manuscript. We also thank EMBL-EBI’s IT Services for the computing cluster on which the decision models were run, and for the credits that paid for the language-model API calls of this study.

## Author contributions

Following the CRediT taxonomy. Conceptualization: F.C., J.S., L.A., B.M.G., A.D., and J.S.-R. Data curation: F.C., J.S., and A.D. Formal analysis: F.C. and J.S. Funding acquisition: J.S.-R. Investigation: F.C. and J.S. Methodology: F.C. and J.S. Software: F.C. and J.S. Supervision: A.D. and J.S.-R. Validation: F.C. and J.S. Visualization: F.C. and J.S. Writing – original draft: F.C., J.S., A.D., and J.S.-R. Writing – review & editing: F.C., J.S., B.M.G., A.D., and J.S.-R.

## Supplementary Information

### Supplementary Notes

#### Supplementary Note 1: background

Researchers consult curated resources to interpret their experiments. Integrators such as OmniPath^15^ and Pathway Commons^21^ combine them into networks, and many computational methods use them as prior knowledge to interpret omics data^22,23^: they test which pathways or gene sets are enriched, or infer the signalling active in a sample, or communication between cells. The value of these resources lies in their curation, and so does their limit: a curator can read only so many papers, and when the curators of connectomeDB2025 re-read the evidence behind six earlier ligand–receptor collections, they did not support 37% of the pairs these listed (16–50% per collection) and found no primary evidence for more than 2,900 distinct pairs^3^.

Text mining removes this limit: machine readers^5,24,25^, programs that turn sentences into structured interactions, annotate papers systematically. INDRA^13^, for example, has run several readers over about 29 million PubMed abstracts and 11 million full-text articles^26^ and assembled what they extracted into mechanistic statements^14^. But in one manual evaluation, between a fifth and a third of individual extractions from a machine reader were incorrect^5^.

Checking whether a paper supports a statement is a curation task. Earlier methods for claim verification^27,28^, paper ranking^29^, and name resolution^30,31^ offer piecewise solutions that need to be integrated into complex pipelines. Generative large language models have the potential to perform complex tasks such as claim verification in an integrated fashion. But they are expensive, and they are correct less often than they claim^8,32^.

#### Supplementary Note 2: other decision models

For the plain question and the guideline prompt, full texts over a model’s input limit were cut to fit (Methods, section 3.1): for mammoth-1, 46 and 74 of the 370 SIGNOR and 25 and 28 of the 144 connectomeDB2025 test statements with a full text (median share of the full text kept, 79–85%); for pplx-decider-v1.1, 320 and 344, and 108 and 113 (45–57%). For pplx-decider-v1.1 these include 36 requests from which the whole full text was removed and the legends shortened (SIGNOR, 10 with the plain question and 16 with the guideline prompt; connectomeDB2025, 4 and 6).

mammoth-1 was 1.9–3.1 points more accurate than GLiDE with each SIGNOR prompt, and within 0.9 points of it on connectomeDB2025; pplx-decider-v1.1 was within 0.6 points on SIGNOR and 1.1–1.9 points lower on connectomeDB2025 (Supplementary Table 1). Each gave the same verdict as GLiDE on 89–96% of the statements, depending on the prompt. On SIGNOR, the optimised prompt’s gain over the plain question, 2.5 points (0.4–4.5) with GLiDE, was 2.9 points (1.0–4.8) with mammoth-1 and 2.3 points (0.0–4.5) with pplx-decider-v1.1. Over the whole connectomeDB2025 test half, reading the paper instead of the abstract alone gained 1.4 points (0.5–2.3) with GLiDE, but 0.2 (−0.9 to 1.4) and 0.6 (−0.6 to 1.6) with the other two. With mammoth-1 on connectomeDB2025, MedCPT passages scored 0.6 points below the full text (−1.1 to −0.1), where the other two models showed no difference.

On calibration, the model cards say that mammoth-1 was trained with cross-entropy plus a Brier term, and that pplx-decider-v1.1 applies one saved temperature (1.009) to its probabilities; GLiDE’s card does not describe how it was calibrated.

#### Supplementary Note 3: how the SIGNOR benchmark was built

Developing a prompt and measuring cost, time, and what the full text adds need more statements than the 95 of ProClaim-eval, and more full texts, so we also built a benchmark from SIGNOR’s curated relations, each with a realistic false statement written from the same paper. Its false statements are synthetic, so the main text reports accuracy only on its curated relations (Fig. 2b,c).

*Curated relations.* From SIGNOR’s causal export of 4 November 2026 (Methods, section 1.1), we took the 25,014 relations between two human proteins that are not labelled as indirect, cite a paper, and carry the curator’s evidence: a sentence or two, usually copied or adapted from the paper, that supports the relation. Of these, 22,856 come from papers that Europe PMC lists as primary research, leaving out reviews, comments, editorials, letters, errata, and retracted papers, and 22,735 of those have a mechanism and effect that our templates can express (Methods, section 2). Supplementary Fig. 2b gives the relations left after each step.

*True statements.* We chose 1,200 relations, one per paper. Realistic false statements often use another protein that the same paper discusses, for example claiming that X acts on Z when the paper shows X acting on Y and Y acting on Z. We therefore took relations that share a protein with another SIGNOR relation from their paper, as X–Y and Y–Z do, starting with the papers that name the most other SIGNOR proteins. The benchmark gives a model only the paper’s title, abstract, and open-access full text, which may lack what the curator read. A language model (Claude Sonnet 5.5) therefore checked that this text holds the curator’s evidence: it quoted the passage with the evidence and the names the text uses for both proteins, and reported any passage against the relation (about another protein, showing the reverse relation, or contradicting the effect), without judging whether the evidence is convincing. We kept a relation if code found the quotes in the text, nothing was against it, and the text names at least two other SIGNOR proteins, and stopped at 1,200 (2,302 checked). The evidence was in the abstract for 814 relations and in the full text for 386.

*Training and test halves.* We split the 1,200 papers at random into 700 training and 500 test papers, keeping papers whose SIGNOR relations share a protein pair in the same half.

*Decoys.* A false statement made by rule, such as the true statement with a protein that the abstract never names, can be rejected without reading the paper. Instead, a language model (Claude Opus 5.5) wrote one false statement, a decoy, from each paper. Given the true statement, the paper’s text, and SIGNOR’s records for the paper, it wrote an error of one of seven kinds (Supplementary Fig. 2c) that a curator, a text-mining system, or a language model could realistically make, or flagged the true statement if the text did not support it. Each decoy went through two checks. Code checked that it differs from the true statement, names only proteins that the text names, and is not made true by a SIGNOR relation. A model of another family (Gemini 4 Argon), shown only the decoy and the text, rejected it if a passage supports it or if it is unrealistic for the paper. A decoy that failed went back to the writer, at most twice.

*Final sets.* We left out 166 papers: those whose true statement was flagged, those without a decoy that passed both checks, and test papers that share a protein pair with a training statement. The benchmark has 613 training and 421 test papers, each with one true statement and one decoy.

#### Supplementary Note 4: a decision model matches frontier language models at a fraction of the cost

On the two re-curations (Fig. 1a), GPT-6.1 sol’s accuracy minus the decision model’s was 2.1 points on ProClaim-eval (−7.0 to 11.2) and 0.8 points on connectomeDB2025 (−1.8 to 3.4): neither interval excludes zero, and with 95 statements the first is wide (paired differences and other metrics in Supplementary Tables 2, 3, and 4).

On the SIGNOR test half, whose false statements are synthetic, the four models were within 1.4 points of each other with the optimised prompt (Supplementary Table 4). With the plain question, GPT-6.1 sol reached 91.3% there (89.5–93.1), 2.7 points above the decision model with the optimised prompt (0.5–5.1; Supplementary Table 3).

Claude Opus 5.5 and GLM-5.3 cost up to US$36,327 per million statements and took up to 6.9 seconds per statement, so the three language models cost 87 to 469 times as much as the decision model and took 17 to 31 times as long (Fig. 1a,b; Supplementary Table 6).

*Statements left unanswered* (Supplementary Fig. 3). With the optimised prompt, Claude Opus 5.5 left 66 SIGNOR and 218 connectomeDB2025 test statements unanswered, of which 32 and 128 were true; GLM-5.3 left 44 and 59, of which 38 and 37 were true. These count as wrong in every other comparison. Here, we also compare each model with the decision model on the statements it answered, which need not be a random sample of the benchmark. On these, Claude Opus 5.5 was correct on 96.0% (SIGNOR, 776 statements) and 86.6% (connectomeDB2025, 656), against 88.5% and 86.3% for the decision model; GLM-5.3 was correct on 92.9% (798) and 87.9% (815), against 89.3% and 85.8%. Brier scores (summed over the two answers, from 0 to 2) were 0.089 against 0.168 and 0.188 against 0.215 for Claude Opus 5.5, and 0.135 against 0.157 and 0.203 against 0.220 for GLM-5.3. The 95% interval of the difference excludes zero only for Claude Opus 5.5 on SIGNOR (−0.080, −0.103 to −0.057); the other three differences were −0.027 (−0.056 to 0.002), −0.022 (−0.052 to 0.008), and −0.017 (−0.049 to 0.013). Supplementary Fig. 4 compares all four models on the statements Claude Opus 5.5 answered. On ProClaim-eval, Claude Opus 5.5 left 8 statements unanswered with the plain question (3 of them true) and GLM-5.3 8 with the optimised prompt (6 true); each was correct on 79.3% of the 87 it answered, against 80.5% for the decision model on the same statements (Supplementary Table 2).

*Cost* (Methods, section 8). Per benchmark, the optimised prompt on the decision model cost US$104 (100–108) per million SIGNOR and US$52 (50–55) per million connectomeDB2025 statements, and GLM-5.3 US$37,200 (32,400–42,200) and US$35,500 (30,500–40,500). A request left unanswered is not stored: its tokens are those its record states or, for the requests Claude Opus 5.5 refused with the optimised prompt, those counted when the same requests were sent once more, and are otherwise estimated from the request’s length. A refusal is billed here for its input tokens; Anthropic bills a refusal before any output only in some categories, and the test runs did not store the category. GLM-5.3’s reasoning is counted in its output tokens, and a reply that reached the 64,000-token output limit while reasoning is billed as 64,000 output tokens. Of GLM-5.3’s cost over both test halves, 54% is the replies that reached the limit and 39% the reasoning of the answered replies; the interval reflects only the sampling of papers.

*Capacity* (Methods, section 8). With the optimised prompt the decision model’s capacity was 13,300 statements per hour, within 5% of the inverse of its mean time per statement one request at a time: one request already kept the GPU busy. At this rate, a million statements would take about three days on one GPU. Each GPU serves its own copy of the model, so capacity should grow in proportion to the number of GPUs; we timed one.

#### Supplementary Note 5: the decision model is better calibrated than frontier language models

Supplementary Table 5 gives each model’s mean confidence, accuracy, and calibration error (Methods, section 7) on the statements it answered, each with the optimised prompt, against the decision model’s calibration error on the same statements. GPT-6.1 sol’s error was ten times the decision model’s, and Claude Opus 5.5 was underconfident. Over all 1,811 statements, 62% of the decision model’s verdicts with a confidence between 0.5 and 0.7 were correct. On connectomeDB2025, its median confidence was 0.92 where it and GPT-6.1 sol were both correct and fell to 0.73–0.78 where they disagreed or were both wrong; GPT-6.1 sol’s was 0.95 or higher in every group (Fig. 1d).

GPT-6.1 sol’s probabilities still ranked statements well: accepting only the statements it gave a probability of at least 0.99 raised the share of true statements among those accepted on connectomeDB2025 from 89.5% to 96.1%, while keeping 62% of the true statements (Supplementary Fig. 5b). Such a threshold has to be found on labelled data, because GPT-6.1 sol’s stated probabilities overstate its accuracy.

The confidence of the two other decision models also rose with their accuracy: over the test halves of both benchmarks, 99% of the verdicts of mammoth-1 and 96% of those of pplx-decider-v1.1 with a confidence of at least 0.95 were correct, against 64% and 55% of those below 0.7. The mean confidence of mammoth-1 was 0.84 against an accuracy of 88% (slightly underconfident), and that of pplx-decider-v1.1 was 0.90 against 85% (overconfident), whereas GLiDE’s 0.85 was close to its 87% on the same statements (Supplementary Table 1). A model’s confidence should therefore be checked on labelled statements before setting a threshold.

*The decision model and GPT-6.1 sol* (Supplementary Fig. 5c). The two models gave the same verdict on 84% of the test statements of each benchmark. GPT-6.1 sol was the stricter of the two: it rejected more statements, true and false. With its threshold raised to keep as many true statements as GPT-6.1 sol kept, the decision model’s accepted statements were 97.5% true on SIGNOR and 86.7% on connectomeDB2025, against 99.4% and 89.5% for GPT-6.1 sol.

#### Supplementary Note 6: stricter thresholds trade coverage for precision

A resource that adds records with little review needs to keep false statements out more than it needs to keep every true one, and can set the threshold on P(supported) above 0.5. How much this helps depends on how well the probability ranks false statements below true ones. On the connectomeDB2025 test half, whose false statements are curators’ rejections, the decision model and GPT-6.1 sol ranked them about equally well by the area under the precision–recall curve (AUPRC, 0.917 and 0.922), although GPT-6.1 sol’s receiver operating characteristic (ROC) curve lay slightly higher (area 0.936 against 0.915; Supplementary Fig. 6a,b; Supplementary Table 4). GLM-5.3 (AUPRC 0.796) and Claude Opus 5.5 (0.516) ranked them worse, because the statements they left unanswered count as errors at every threshold.

Raising the decision model’s threshold removed more false statements, at the cost of true ones. At 0.5, it rejected 85% of the false statements and 16% of the true ones; at 0.8, it rejected 95% and 42%. The statements it accepted were then 92% true, against 85% at 0.5; at 0.9 they were 98% true, although only 32% of the true statements were kept (Supplementary Fig. 5b). On SIGNOR, a threshold of 0.7 raised the share of true statements among those accepted from 93% to 98%, while keeping 73% of the true statements (Supplementary Fig. 5a). The two other decision models allowed the same trade: on connectomeDB2025 they ranked false statements about as well as GLiDE (AUPRC 0.929 for mammoth-1 and 0.909 for pplx-decider-v1.1, against 0.917), and a threshold of 0.8 raised the share of true statements among those accepted from 83% to 93% for mammoth-1 and from 82% to 88% for pplx-decider-v1.1, while keeping 55% and 72% of the true statements (Supplementary Table 1).

#### Supplementary Note 7: curation rules and a learned fix raise accuracy, and retrieved passages cut the cost

Supplementary Table 3 gives what each of the three steps of the prompt (Supplementary Fig. 1b) adds to the plain question, on the connectomeDB2025 test half and, for SIGNOR, on ProClaim-eval and on the test half with synthetic false statements; Supplementary Table 4 gives the sensitivity and specificity behind each change. The two other decision models (mammoth-1^17^ and pplx-decider-v1.1^18^) showed the same pattern at every step (Supplementary Table 1).

The curation rules raised accuracy on connectomeDB2025, mostly because the decision model rejected more of the statements that curators had rejected. On SIGNOR, the evidence is weaker. On ProClaim-eval, the model accepted 19 of the 37 true statements where it had accepted 13 (Supplementary Table 7), but with 95 statements the interval of the gain includes zero. On the test half with synthetic false statements, the rules made no difference, although they helped on the validation set, where we checked them. A likely reason is that connectomeDB2025’s rules state why curators reject an interaction (for example, one rule is that the ligand must bind the receptor outside the cell). In contrast, SIGNOR’s rules mostly define what a record means, and the plain question already rejected most of SIGNOR’s decoys.

Retrieved passages changed no verdict on ProClaim-eval, where 4 statements have a full text. With the optimised prompt, which we ran on all available text of the SIGNOR test half (Methods, section 7), accuracy was 88.7% with all available text and 88.6% with the passages (interval of the difference −1.1 to 0.8). For the guideline prompt on both test halves, the passages lowered the cost per million statements from US$190 to US$76 (Supplementary Table 6), and on one H200 GPU the decision model checked about 13,600 statements per hour against 5,000, not counting the time to retrieve the passages (Methods, section 8).

The self-improvement loop recovered a curation rule that SIGNOR’s manual does not spell out. Of the four fixes the agent tested on SIGNOR, one was kept (Supplementary Table 8). SIGNOR records a binding together with its effect, as in “A binds B, which increases its activity”, but papers often show the binding without measuring the effect. The fix states what SIGNOR’s curators do in practice: the effect may be inferred from the role the paper gives the binding. Of the 168 bindings (SIGNOR’s mechanism “physical association”) among the 613 true statements of the SIGNOR training half, the guideline prompt on MedCPT passages accepted 87 (52%) and the optimised prompt 135 (80%); of the 445 other true statements, it accepted 376 (84%) and 383 (86%). On connectomeDB2025, none of the three fixes tested was kept. Run on the test half, the fix with the largest validation gain was 1.0 point less accurate than the guideline prompt with retrieved passages asked again in the same run (−2.4 to 0.3), which agrees with the decision not to keep it (Fig. 2a, hatched bar; Methods, section 7). The loop helped where many errors shared one cause that a sentence could state.

#### Supplementary Note 8: prompts for the two benchmarks

Each prompt is given as the decision model receives it. Placeholders in braces, such as {claim}, {a}, and {b}, are filled by code with the statement, its first protein, and its second protein.

**The plain question.** Fields: paper_title and paper_abstract, and, when the paper has a full text, paper_fulltext and paper_figure_legends.

Does the paper support the claim: {claim}?

**The SIGNOR guideline prompt.** Fields: claim, title, abstract, full_text, and figure_legends. The question has 23 lines, numbered here (21 rules, besides line 1, the question itself, and line 4, which describes how our statements are worded); after each line, in italics, its source in SIGNOR’s curation manual (by the manual’s own headings) and its kind. Kind: *verbatim*, the line restates the source in plain wording; *reading*, our consequence of the source for judging; *fit*, the line describes our statements (from our definition of the task or the code that writes the statements), not a source rule.

1. Does the paper (title, abstract, and full_text and figure_legends when present) support the claim: {claim}? Read the claim as SIGNOR’s curators record it, under the SIGNOR curation rules below; {a} and {b} are human gene symbols. *Source: our definition of the task (“official human gene symbols”); the plain question’s wording; papers are “validated for reporting relevant content and annotated by trained curators”. Kind: fit*.
2. {a} is the regulator and {b} is the regulated target: the paper must report {a} acting on {b}, and evidence only of {b} acting on {a} does not count. *Source: Directionality: “each interaction has a direction, with a regulatory entity (Entity A) that acts on a regulated entity (Entity B)”. Kind: verbatim + reading (second clause)*.
3. The claim gives SIGNOR’s mechanism (the verb: how {a} acts on {b}) and SIGNOR’s effect (what this does to {b}); the paper must support both. *Source: Mandatory fields: “Effect (e.g. up/down-regulates); Mechanism (e.g. binding, phosphorylation . . . )”; Mechanism: “details about the molecular mechanism of the underlying relationships”; Effect: “the effect . . . that the regulatory entity has on a regulated entity”. Kind: verbatim (definitions) + reading (“must support both”)*.
4. A claim whose verb is ‘acts on’, ‘increases the expression of’ or ‘represses the expression of’ names no specific mechanism. *Source: our definition of the task: functional association is written as “acts on”, and functional association + by expression / by repression as “{a} increases/represses the expression of {b}”; the manual has no “functional association” mechanism. Kind: fit*.
5. Results from animal models count: SIGNOR always maps animal proteins to their human orthologues. *Source: About proteins: “Interactions identified in animal models are ALWAYS remapped to the HUMAN orthologue PROTEINS.” Kind: verbatim + reading (“Results from animal models count”)*.
6. For regulation of transcription, SIGNOR records the target as the protein made from the regulated gene, so evidence about the {b} gene or its mRNA counts for {b}. *Source: About proteins: “The targets of transcriptional regulation events are mapped to the gene product of the regulated gene.” Kind: verbatim + reading (second clause)*.
7. If the paper reports the interaction only for a protein family, without specifying which member is involved, SIGNOR assigns it to the family; if the paper specifies which member is involved, SIGNOR assigns it to that member, and if it shows that all members are involved, SIGNOR assigns it to them and also to the family. *Source: About proteins: “without specifying which family member, the interaction must be assigned to the family”; “specified which family member is involved, the interaction must be assigned to the protein”; “the interaction is also assigned to the family”. Kind: verbatim*.
8. If the paper reports the interaction only for a protein complex, without specifying which subunit is involved, SIGNOR assigns it to the complex; if the paper specifies which subunit is involved, SIGNOR assigns it to that subunit. *Source: About proteins: “is not specified which complex subunit is involved, the interaction must be assigned to the Complex”; “it is specified which complex subunit is involved, the interaction must be assigned to the Protein”. Kind: verbatim*.
9. If the paper specifies which subunit is involved and says that it acts as part of a complex, SIGNOR still assigns the interaction to that subunit, not to the complex. *Source: About proteins, Modulator and Target COMPLEX: “it is specified which complex subunit is involved, the interaction must be assigned to the Protein. However, if . . . the protein is part of the complex . . . the complex id shall be reported in the column MODULATOR_COMPLEX”. Kind: verbatim (consequence only)*.
10. Each claim is a SIGNOR relation marked direct, and SIGNOR marks a relation direct only when the paper reports evidence that it is direct. *Source: our definition of the task (“All statements are SIGNOR relations that are not marked indirect”); Direct: “curators annotate whether the manuscript reports evidence that the annotated relationship is direct”. Kind: fit (first clause) + verbatim (second clause)*.
11. SIGNOR calls a relation direct when {a} acts immediately upstream of {b} and no intermediate step of regulation can be inferred from the paper; when intermediate steps are implied, the relation is indirect. *Source: Direct: “the regulator acts immediately upstream of the target and no intermediate regulation is inferable from the sentence or the evidence . . . ‘INDIRECT’ . . . implying intermediate steps of regulation”. Kind: verbatim*.
12. For a claim whose verb is ‘acts on’, ‘increases the expression of’ or ‘represses the expression of’, SIGNOR counts regulation of the transcription of {b} as direct only when it is clear that {a} binds the promoter or DNA of the {b} gene; without such evidence it is indirect. *Source: Direct: “ ‘direct’ those transcription relationships in which it is clear that the regulator (transcription factor) binds the promoter of the target gene . . . ‘indirect’ when no such evidence is provided”; Mechanism table: “transcriptional regulation . . . if DNA binding* DIRECT=’YES’*, else* DIRECT=’NO’*”. Kind: verbatim (“promoter” from the prose, “DNA” from the table) + fit (scope: the three verbs)*.
13. For a claim whose verb is ‘acts on’, ‘increases the expression of’ or ‘represses the expression of’, SIGNOR always counts post-transcriptional regulation and translation regulation of {b} as indirect. *Source: Mechanism table: “post transcriptional regulation NO”; “translation regulation NO”. Kind: verbatim + fit (scope, as line 12)*.
14. SIGNOR counts a relation as direct when its mechanism is binding, guanine nucleotide exchange factor activity, or one of the modification reactions phosphorylation, dephosphorylation, ubiquitination, deubiquitination, acetylation, deacetylation, methylation, demethylation, sumoylation, desumoylation, glycosylation, hydroxylation and cleavage. *Source: Mechanism table: “binding YES”, “guanine nucleotide exchange factor YES”, “post translational modification and enzymatic reactions* YES” with its list (the rows matching our statements’ verbs only). Kind: verbatim*.
15. The sign of the effect must match the paper: positive (‘increases’, ‘activates’, ‘stabilizes’) or negative (‘decreases’, ‘inhibits’, ‘destabilizes’, ‘represses’). *Source: Effect: “curators provide information about the effect (positive or negative)”. Kind: verbatim (positive/negative) + reading (“must match”); word lists fit our statements*.
16. ‘Which increases its activity’ or ‘which decreases its activity’ means that the action of {a} affects the activity of {b}: SIGNOR describes an effect as acting on the function of {b}, either on its activity or on its quantity (by expression or stability), so ‘activity’ covers an effect on what {b} does rather than on how much {b} there is. *Source: Effect: “up-regulates activity -> used when the action of the regulator affects the ACTIVITY of the target” (and down-regulates activity); “A regulatory entity can act by up-regulating or down-regulating the function of another entity. It is also possible to specify if the regulation acts on the activity or on the quantity”. Kind: verbatim (meaning); clause wording fit*.
17. ‘Which increases its amount’ or ‘which decreases its amount’ is SIGNOR’s generic effect on the quantity of {b}: it says that {a} changes the amount of {b}, not how. *Source: Effect: “up-regulates quantity -> generic, used when the action of the regulator enhances the QUANTITY of the target with no reference to the underlying mechanism” (and down-regulates quantity). Kind: verbatim (meaning; the “used when” condition is not stated); clause wording fit*.
18. ‘Which stabilizes it’ means that {a} represses the degradation of {b}; ‘which destabilizes it’ means that {a} induces the degradation of {b}. *Source: Effect: “by stabilization -> . . . the action of the regulator is to repress the degradation of the target”; “by destabilization -> . . . to induce the degradation of the target”. Kind: verbatim; clause wording fit*.
19. ‘Increases the expression of {b}’ and ‘which increases its expression’ mean that {a} positively modulates the transcription or translation of {b}; ‘represses the expression of {b}’ and ‘which represses its expression’ mean that {a} represses the transcription or translation of {b}. *Source: Effect: “by expression -> . . . positively modulates the transcription or the translation of the target”; “by repression -> . . . represses the transcription or the translation of the target”. Kind: verbatim; clause wording fit (both ways our statements write expression)*.
20. ‘Which activates it’ and ‘which inhibits it’ are SIGNOR’s generic up-regulation and down-regulation: they give the sign only, not whether the activity or the quantity of {b} changes. *Source: Effect: “up-regulates -> generic, used when no additional info is provided”; “down-regulates -> generic . . . ”. Kind: verbatim (meaning) + reading (after the colon); the “used when” condition is not stated; clause wording fit*.
21. The minimum requirement is that the interaction is discussed in this paper; an interaction known from elsewhere but not discussed in this paper does not count. *Source: Type of evidence accepted: “The minimum requirement for an interaction to be captured from a reference is that the interaction is discussed in the reference”. Kind: verbatim + reading (second clause)*.
22. Experimental evidence of the effect of {a} on {b} is the most encouraged evidence; discussion of that effect, in an article or in a review, is also accepted. *Source: Type of evidence accepted: “1) Experimental evidence of the effect of the regulator on the target . . . 2) Discussion in a review about the effect of the regulator on the target”; experimental evidence “HIGHLY ENCOURAGED”; the interaction discussed “in the reference (best in an article but reviews are acceptable)”. Kind: verbatim*.
23. A causal effect mentioned only in passing, with no further discussion, is the weakest type of evidence SIGNOR accepts. *Source: Type of evidence accepted: “The types of evidence are ranked as follows: . . . 3) Causal effects mentioned en passant with no further discussion. HIGHLY DISCOURAGED”. Kind: reading (listed under “accepted”, ranked last)*.

Answers:

SUPPORT: The paper supports the claim: under these SIGNOR rules, a curator would record it from this paper.

REFUTE: The paper does not support the claim: under these SIGNOR rules, a curator would not record it from this paper.

*Source: Type of evidence accepted: “The minimum requirement for an interaction to be captured from a reference is that the interaction is discussed in the reference”; records use a controlled vocabulary, not the paper’s words*.

**The connectomeDB2025 guideline prompt.** Fields as for SIGNOR. The question has 15 lines; after each line, in italics, its source, its kind (as above), and whether the rule is stated in the papers’ text or inferred from a rejection category, a curator comment, or an example. Sources: §1, the connectomeDB2025 paper^3^; §2, the rejection categories and curator comments of its Supplementary Table 1, with the number of rejected interactions in parentheses; §3, the connectomeDB2020 paper; §4, the 2015 paper.

1. Does the paper (title, abstract, and full_text and figure_legends when present) support the claim, read under the connectomeDB curation rules below? {a} and {b} are human gene symbols. *Source: our definition of the task; statements use human gene symbols (mouse symbols mapped to their human orthologue). Kind: fit*.
2. The paper itself must provide primary experimental evidence for the pair. *Source: §1: “each pair requires primary experimental evidence in a research article or preprint”; “an assertion that a specific publication provides primary evidence”; §2 “No primary evidence” (2929). Kind: verbatim (“itself” from “a specific publication provides”). Stated*.
3. Review articles do not count as support. *Source: §1: “references were screened to exclude review articles”; §1 search prompt “Exclude reviews . . . ”; §2 the table’s* Review: Yes/No *column. Kind: verbatim. Stated*.
4. High-throughput protein-protein interaction data without direct experimental validation of the pair does not count as primary support. *Source: §1: “high-throughput protein–protein interaction data without direct experimental validation should be approached with caution”; §2 comment “High throughput” (154) under “No primary literature support”; §4: such pairs only “putative”. Kind: reading (the papers say “with caution”; the rejections are what the curators did). Inferred (rejection category), backed by stated caution*.
5. The evidence must show that {a} and {b} directly bind to or interact with each other as a ligand-receptor pair. *Source: §1 curators’ search prompt: “primary evidence that {ligand} and {receptor} directly bind to or interact with each other as a ligand-receptor pair”; §1 “failed to uncover direct experimental evidence”. Kind: verbatim. Stated (search prompt)*.
6. In the connectomeDB papers, a ligand-receptor interaction is one in which a ligand produced by one cell binds to a receptor on another cell, triggering intracellular signalling cascades. *Source: §1 (background, 2025 paper): “ligand–receptor interactions, in which a ligand produced by one cell binds to a receptor on another, triggering intracellular signalling cascades”; §1 “did not represent a true ligand–receptor relationship”; §2 “Not a ligand-receptor pair” (191); §4 “not a genuine ligand or receptor”. Kind: verbatim (attributed as the papers’ description, not as a curation criterion). Stated*.
7. The paper does not have to show that the interaction of {a} with {b} triggers signalling inside the cell. *Source: §1 search prompt asks only that the two “directly bind to or interact with each other as a ligand-receptor pair”; no §2 rejection category is about signalling not shown. Kind: reading. Inferred (from the criterion and the absence of a rejection category)*.
8. An interaction that takes place inside the cell is not a ligand-receptor pair. *Source: §2 comment “Intracellular interaction” (289) under “Not a ligand-receptor pair”; §1 FGF11–FGF14 “intracellular proteins not involved in cell–cell signalling”. Kind: reading. Inferred (rejection category, with a stated example)*.
9. An interaction between two proteins on the same cell (in cis) is not a ligand-receptor pair. *Source: §2 comment “In-cis interaction” (64) under “Not a ligand-receptor pair”; §1 description “one cell . . . another”. Kind: reading. Inferred (rejection category)*.
10. connectomeDB covers only peptide-based ligands: {a} and {b} must interact as proteins, and signalling through a non-peptide ligand does not count. *Source: §1: “peptide-based ligand–receptor pairs”; “does not model signalling via non-peptide ligands”; §2 comment “Not a protein-protein interaction” (25). Kind: verbatim (scope) + reading (“must interact as proteins”). Stated (scope) + inferred (rejection comment)*.
11. Direction matters: {a} must act as the ligand and {b} as the receptor; evidence only of {b} acting as the ligand for {a} does not count. *Source: §1: “simplex directional interactions”; §2 comment “Wrong direction” (15). Kind: reading. Stated (directional model) + inferred (rejection comment)*.
12. When the paper shows signalling in both directions, with signals triggered in both cells, connectomeDB records two directional interactions, so the paper supports the pair in either direction. *Source: §1: “In the case of bidirectional signalling, where signals are triggered in both cells, the pair is modelled as two directional interactions.” Kind: verbatim + reading (after “so”). Stated*.
13. connectomeDB splits heteromeric ligands and receptors into single-protein pairs: evidence that a heteromeric ligand containing {a} binds {b}, or that {a} binds a heteromeric receptor containing {b}, counts for the pair. *Source: §1: “For heteromeric receptors and ligands, connectomeDB splits complexes into simplex pairs” and the TNFSF13:TNFSF13B example; §3 (2020) excluded heteromers. Kind: verbatim + reading (after the colon, from the example). Stated (2025)*.
14. Only evidence from vertebrate species counts: evidence about the orthologues of {a} and {b} in other vertebrates counts, including cross-species experiments in which the ligand and the receptor come from different vertebrate species. *Source: §1: “retaining only those derived from vertebrate species”; “1199 pairs were supported by cross-species experiments”; “anchored to 3550 human ortholog pairs and 29 mouse-specific pairs”. Kind: verbatim + reading (orthologues count). Stated*.
15. The proteins studied in the paper must be the products of the genes {a} and {b}; evidence about a protein that cannot be tied to a specific gene does not count. *Source: §1: “Other reasons included incorrect gene symbols”; §2 comments “Wrong gene symbol” (4), “Old paper without gene symbol” (18). Kind: reading. Stated (reason) + inferred (comments)*.

Answers:

SUPPORT: Under these connectomeDB rules, this paper is evidence for the claim as stated.

REFUTE: Under these connectomeDB rules, this paper is not evidence for the claim as stated.

**The fix in the SIGNOR optimised prompt.** The SIGNOR optimised prompt is the guideline prompt above with one further line at the end of the question, after line 23: the rule of fix X1, which the self-improvement agent wrote (Methods, section 5). Only the rule reaches the decision model; the other fields are the agent’s record of the fix. The fix in full:

id: X1

cluster: binding claims rejected because the effect on the target is not measured

errors: about 40 of the 116 errors on folds 1-3 (47 false REFUTE on physical association, mostly ‘binds …, which increases its activity’ / ‘activates it’; interactome, co-immunoprecipitation, complex-membership and structure papers)

cause: In these true statements the paper shows the regulator binding the target (pull-down, co-IP, mass spectrometry, crystal structure, membership of a complex or adaptor role) but measures no change in the target’s activity or amount; the prompt then rejects the effect. The rule “ ‘Which increases its activity’ … means that the action of {a} affects the activity of {b}” is read as requiring a measured change, but the curators’ decisions record a binding with the effect implied by the role the paper gives it (a partner, adaptor or complex member that joins the target in its function is recorded as up-regulating its activity) without a measurement. The fix tells the prompt that for binding the effect only has to agree with the role described, while the sign must still not be contradicted.

kind: rule

rule: For a claim whose verb is ‘binds’, SIGNOR records the effect implied by the role the paper gives the binding (for example, a partner, adaptor or complex member that joins the target in its function is recorded as increasing its activity or activating it), so a paper that shows the regulator binding the target supports the claim when the effect agrees with that role and is not contradicted by the paper, even if no change in the target’s activity or amount is measured.

expected: Should turn right most false REFUTEs on ‘binds’ claims with up-regulating effects (about 30-40) and some with down-regulating or stability effects where the role is stated. Could turn wrong ‘binds’ statements whose effect is wrong (wrong effect / wrong mechanism kinds) if the prompt stops checking the effect, and contrasted-protein binding statements; the sign clause should limit this.

#### Supplementary Note 9: lack of full-text access limits accuracy

To measure what the full text adds, we gave the decision model each test statement whose paper has an open-access full text a second time, with the title and abstract alone (below). Reading the paper made it more accurate on both benchmarks (Supplementary Fig. 7a,b). On SIGNOR, its accuracy on these statements rose from 82% to 92% (odds ratio of a correct verdict 5.2, 95% credible interval 2.5–12.6): the paper fixed 41 verdicts and broke 7. On connectomeDB2025, accuracy rose from 76% to 85% (odds ratio 3.6, 1.3–11.3; 15 verdicts fixed, 3 broken). Over both benchmarks, on 514 statements, accuracy rose from 81% to 90% (56 verdicts fixed, 10 broken). Without the synthetic false statements, on the 185 SIGNOR relations and the 144 connectomeDB2025 pairs, accuracy rose from 76.3% to 85.7% (40 verdicts fixed, 9 broken; 9.4 points, 5.5–13.6, by the paired bootstrap), the result given in the main text. On the SIGNOR relations alone, it rose from 76.2% to 86.5% (25 fixed, 6 broken). The other two decision models gained as much from the paper on SIGNOR, but not on connectomeDB2025 (Supplementary Table 1).

Across papers, the decision model was also more accurate on SIGNOR statements whose papers are open access than on the others (91.6% against 86.2%), although these papers may differ in other ways and connectomeDB2025 showed no such difference (Supplementary Table 9).

*Abstract against paper.* The effect of reading the paper is the paired odds ratio of a correct verdict, paper against abstract, from a Bayesian conditional logistic model on the discordant statements (correct with exactly one of the two). The log odds ratio has a Normal(0, 1) prior, and a random intercept per paper (Normal(0, *σ*), *σ* ∼ HalfNormal(1)) accounts for statements from the same paper. We report its posterior median and 95% equal-tailed credible interval (PyMC^33^; four chains of 2,000 draws). With one odds ratio for true and one for false statements, this model gave: on SIGNOR, the paper fixed 25 and broke 6 verdicts on true statements (odds ratio 3.5, 1.6–8.6) and fixed 16 and broke 1 on false ones (5.9, 2.0–20.1); on connectomeDB2025, 12 and 1 on true statements (4.7, 1.5–17.3) and 3 and 2 on false ones (1.3, 0.3–5.3). As checks we used the priors Normal(0, 0.5) and Normal(0, 2.5), a mixed model on all paired verdicts with random intercepts per statement and per paper, an exact McNemar test, and the paired bootstrap of Methods, section 7. The two priors and the mixed model gave SIGNOR odds ratios of 3.2 (1.8–6.0), 7.0 (3.0–25.5), and 4.6 (2.4–9.2), and connectomeDB2025 2.1 (0.97–4.4), 5.9 (1.7–32.5), and 2.9 (1.3–7.0); McNemar *p* = 6 × 10^−7^ and 0.008. By the paired bootstrap, the paper raised accuracy by 9.2 points (5.9–12.7) on SIGNOR and 8.3 (2.9–14.7) on connectomeDB2025. No fit had divergences, and *R̂* of the odds ratios was at most 1.002.

#### Supplementary Note 10: text mining and the decision model together extend curated prior knowledge

INDRA’s belief score is produced by a machine-learned model trained against a labeled curation corpus using features including how many times each reader and database reported the interaction (Supplementary Fig. 8); the score does not take into account the text content of the sentences, abstracts, or papers behind the interaction^34^. Because it is influenced by how many times a statement is reported, belief often rates highly what is already well documented. We tested this on phospholamban (PLN) and ten genes drawn at random (Methods, section 9.1). High beliefs were far more common among interactions with a curated pair (Methods, section 9.4): a quarter of these have a belief of at least 0.6, against 4% of the new interactions (Supplementary Fig. 9a). Most new interactions rest on a single sentence (69%; Supplementary Fig. 9b). Of the 1,267 activations that REACH^5^ extracted from a single sentence, 1,184 have a belief of 0.37, and four such values cover 70% of the single-sentence interactions (Supplementary Fig. 10). Belief, therefore, is limited in particular for new interactions that may only have been mentioned once.

Unlike belief, the decision model reads the evidence text (Methods, sections 9.2 and 9.3). On the 60 new interactions that a domain expert judged (Methods, section 9.5), the decision model separated those the expert found supported from the others, whereas belief did not (Fig. 2d,e): the 95% confidence interval of the area under the ROC curve was 0.88–1.00 for the decision model and 0.42–0.71 for belief.

*Examples from the expert review of INDRA interactions* (Methods, section 9.5). Among the interactions the expert found unsupported, readers had grounded a drug or chemical to a gene, such as tofacitinib (“TOF”) to FEZF2 and carbon tetrachloride (“CCl”) to the CCL chemokines, or read an indirect effect as a direct one: that PKA phosphorylates CREB, which induces PEPCK, became PKA phosphorylating PCK2. Where the decision model disagreed with the expert, the cases were borderline: it rejected an effect stated for a mutant protein and one only implied, and accepted two activations where the sentences report a rise in expression and an increase where the sentence implies a decrease. The first sample (best decision-model probability below 0.5) held 6 interactions of AQP4, 5 of PCK2, 4 each of HOXA1 and JAK3, 3 of CXCL16, 2 each of PLN, NKX6-1, and FOXC2, 1 each of UCP3 and IL31, and none of MMP7; the second held 5 of MMP7, 4 each of HOXA1 and JAK3, 3 each of NKX6-1, CXCL16, and FOXC2, 2 each of PCK2, UCP3, and IL31, and 1 each of PLN and AQP4.

*Time to check text-mined interactions.* On one NVIDIA H200 GPU, with 16 requests in flight and no cached answers, the decision model checked PLN’s 4,725 sentences in 17 minutes (about 16,400 an hour). At this rate, checking one evidence sentence each for the 5.9 million statements assembled by INDRA from a corpus of some 570,000 articles, released in Bachman et al.^14^, would take about 360 GPU-hours, or 15 days on one GPU.

#### Supplementary Note 11: what the decision model is told about each name

Code writes the facts about each name (Methods, section 9.3) as plain sentences, in the same way for every gene and without labels. The name is the one that INDRA records for the entity in the sentence.

*Paper facts.* The facts first state what the entity is: its HGNC full name, the member genes of a FamPlex family, or its kind, such as a chemical. If the paper’s title or abstract defines the name, as in “phospholamban (PLB)” or “PLB (phospholamban)”^35^, they give the definition and whether it contains one of the entity’s names (its HGNC symbol, full name, aliases, and previous symbols, or those of a family’s genes). They then state whether the paper’s MeSH headings or substances name the entity, and list the headings and substances. Names are matched regardless of hyphens, spaces, the word “protein”, and qualifiers, so “aquaporin-4” names AQP4 (“aquaporin 4”), and a name shared by a family’s genes, such as “Janus kinase”, names each of them.

*Similar papers.* Many papers use an abbreviation without defining it, but related papers often define it. For each paper with INDRA evidence for the gene, text-mined or imported from databases, we embedded its title, abstract, and MeSH headings with PubMedBERT^36^ and took as its similar papers the 20 others with the highest cosine similarity. The facts give how many of the paper’s 20 similar papers define the name in their title or abstract, with their five commonest definitions and counts, and the five commonest definitions over all the gene’s papers (Supplementary Fig. 11).

#### Supplementary Note 12: a case study of the text-mined partners of phospholamban

Phospholamban (PLN) regulates SERCA2a, the calcium pump of the cardiac sarcoplasmic reticulum, and its most prevalent pathogenic variant, R14del, causes dilated and arrhythmogenic cardiomyopathy^37^, so its molecular interactions are of mechanistic interest. It is well curated, so its curated partners can serve as a reference, but hard for text mining, because both its common names are abbreviations with other meanings. “PLB” can mean plumbagin or pursed-lip breathing, and “PLN” a popliteal or pancreatic lymph node or pseudolysin. INDRA’s text-mined sentences for PLN name 604 partners. Of these, 17 are curated, including 12 of PLN’s 13 curated partners (Supplementary Fig. 12a,b).

In a grounding error, a reader maps an abbreviation to PLN that means something else in the paper (Supplementary Fig. 13). Of the 576 papers with INDRA evidence for PLN that define PLB or PLN in their title or abstract, 428 mean phospholamban and 148 something else, such as plumbagin for PLB (32 papers) or lymph nodes for PLN (54). With a paper’s own definition hidden, its 20 most similar papers (Methods, section 9.3) gave the correct meaning for all 428 and for 134 of the 148 (Supplementary Fig. 11).

At a cut-off of 0.8, the decision model kept 66 of the 604 partners (Supplementary Fig. 12b,c): 16 of the 17 curated partners that INDRA mentions and 50 that are not curated. A belief cut-off of 0.8 kept 19 partners, 13 of them curated. The 0.8 cut-off keeps lists of different lengths, because belief rarely reaches it. Ranked, the two scores recover curated partners alike (Supplementary Fig. 14): of their first 66 partners, as many as the decision model keeps, 16 of the decision model’s and 15 of belief’s are curated, and of their first 20, 8 of the decision model’s and 13 of belief’s.

#### Supplementary Note 13: the decision model also detects real curation errors

On connectomeDB2025, where the true and the false statements are both curators’ decisions, the decision model accepted 84.0% of the statements curators accepted and rejected 85.1% of those they rejected (Supplementary Fig. 15b). On the SIGNOR test half, it rejected 94.1% of the decoys but accepted only 83.1% of the true statements (Supplementary Fig. 15a). SIGNOR’s decoys, however, are synthetic. Two sets of existing SIGNOR records that were checked again, and that played no part in development, show what the decision model does with records that are wrong.

First, the 95 ProClaim-eval^11^ statements we used (Methods, section 1.2) are 60 SIGNOR records that experts judged true or false, 26 of them false, and 35 statements that reverse the effect of a record. For 91 of the 95, there is no open-access full text, so the decision model read only the abstract. It rejected 24 of the 26 records judged false and 30 of the 32 reversed statements labelled false, but accepted only 21 of the 37 true statements. Some of the other 16 may be true and yet not shown by the paper that SIGNOR cites, or by its abstract. Each language model, with its more accurate prompt, likewise rejected most false statements (84–93%) and accepted fewer of the true ones (51–62%; Supplementary Table 2).

Second, while we built the benchmark, language models flagged and excluded 886 curated SIGNOR records because the text of their paper conflicted with the record, or did not contain its evidence or the name of one of its proteins, or because the decoy writer flagged it as unsupported (Methods, section 1.1). No curator has confirmed the flags, so they are putative errors, not confirmed ones. The decision model accepted 36% of them, far fewer than the true statements of the test half (83%) and more than its decoys (6%; Supplementary Fig. 15c). For every reason for exclusion but one, it accepted 20–25% of the records; where a protein’s name was not found in the text, it accepted 56%, and a missing name is weaker evidence against a record than a conflict with the text (Supplementary Table 11).

*ProClaim-eval*. Of the 95 ProClaim-eval statements, 9 share a paper or a protein pair with our SIGNOR test half (Methods, section 1.2). Without them, on 86 statements, the optimised prompt was correct on 76.7% (67.5–85.4) and the plain question on 69.8% (61.6–77.4), against 78.9% (70.5–86.8) and 71.6% (63.5–79.1) on all 95 (Supplementary Table 7); GPT-6.1 sol with the plain question was correct on 79.1% (70.2–87.4), against 81.1% (73.2–88.4).

### Supplementary Discussion

A funnel in which each stage passes on only what it cannot settle has long been proposed, both to triage the literature for curators with text mining^6,29^ and to cut cost with cascades from a fast model to a slower but more accurate one^7,38,39^. Machine readers extract candidate interactions from the literature. The decision model checks each one against its text and, because its probabilities are calibrated, accepts or rejects the statements it is confident about with tunable precision. A frontier language model then reads only the few uncertain statements remaining, and writes what the decision model cannot: the reasons for its verdict. Curators see these statements and the existing records that the decision model rejects and can take a final decision.

One limit for performance is what the decision model is given to read: for most statements only the abstract was available, so part of the remaining error may reflect missing information and not the model. Another limit is what it is told about curation. Our self-improvement protocol applied a single fix to SIGNOR, a practice of its curators that the manual does not spell out (Supplementary Note 7). An analysis of the failures by experts could find more such differences between practice and written rules, and add the context a curator brings: for the *PLN* gene, telling the decision model how each paper’s field defines an abbreviation resolved grounding errors that no sentence could. The ground truth annotations also set a limit, because curated records are not always supported by their papers^3,11^. Further developing these strategies can probably further improve accuracy.

Beyond the limitations given in the main text, false statements that an expert has checked are hard to obtain, because resources rarely record what they reject. connectomeDB2025 is an exception, and for SIGNOR ProClaim-eval provides 95 statements, too few to develop a prompt on or to resolve small differences. For the larger SIGNOR benchmark, we therefore relied on language models: one located the evidence for each relation, and Claude Opus 5.5 wrote the decoys, which another model reviewed.

The decision model’s cost and speed allow it to be applied at the scale of the literature. Checking the 74,000 curated protein pairs in OmniPath (Methods, section 9.4) against the papers cited for them, about 350,000 checks, would cost about US$27 and take about a day on one GPU. The checks are independent, so the time should scale with the number of GPUs. The same approach could extend to resources with millions of literature-backed statements, such as INDRA’s text-mined corpus^14^, the annotations of UniProt^40^, and the text-mining evidence of STRING^41^.

## Supplementary Figures

**Supplementary Fig. 1:**
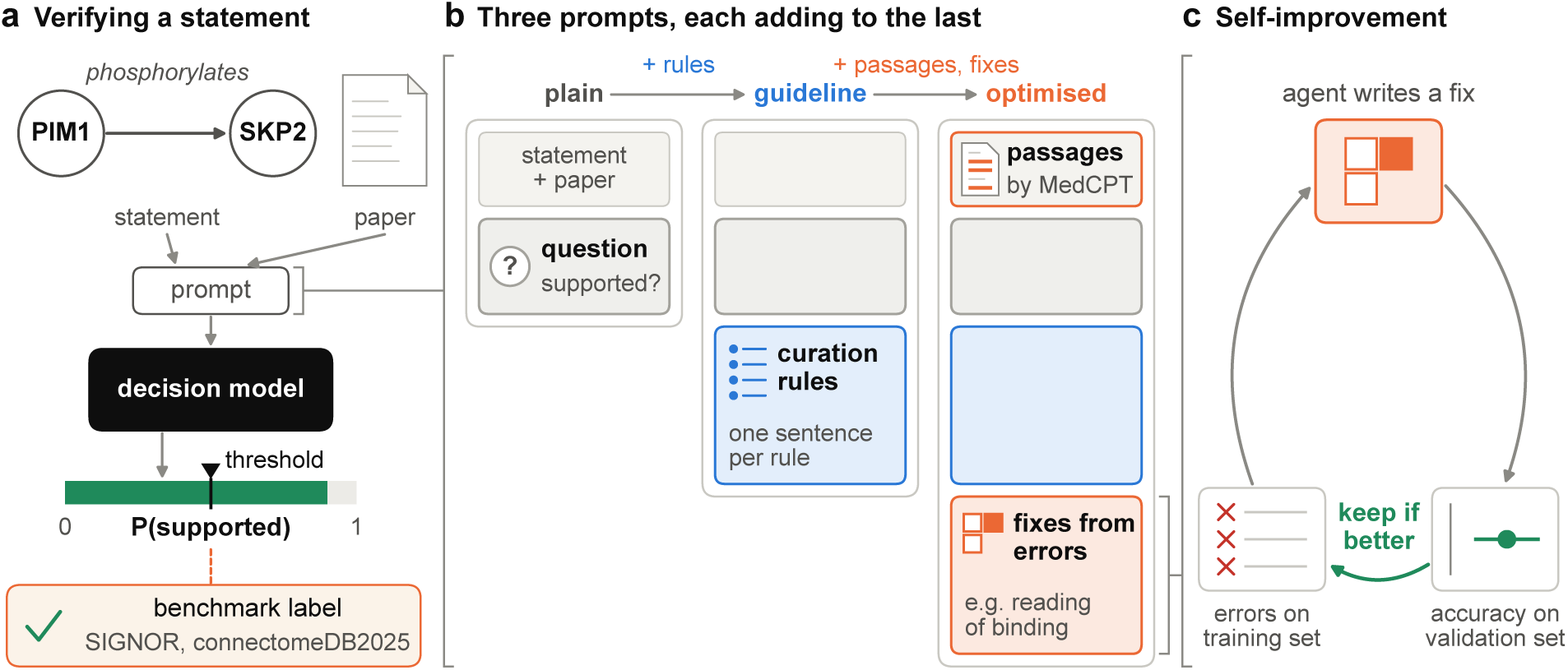
Verifying statements against their papers. **a**, A decision model returns P(supported), the probability that the paper supports the statement; at or above a threshold, the statement is accepted, and the verdict is compared with the benchmark label. **b**, The guideline prompt adds curation rules to the plain question (21 for SIGNOR, 14 for connectomeDB2025); the optimised prompt replaces the full text with passages retrieved by MedCPT and adds the fixes kept in **c**. **c**, An agent writes a fix from the errors on part of the training half (training set), kept only if it raises accuracy on the rest (validation set), which the agent never sees.

**Supplementary Fig. 2:**
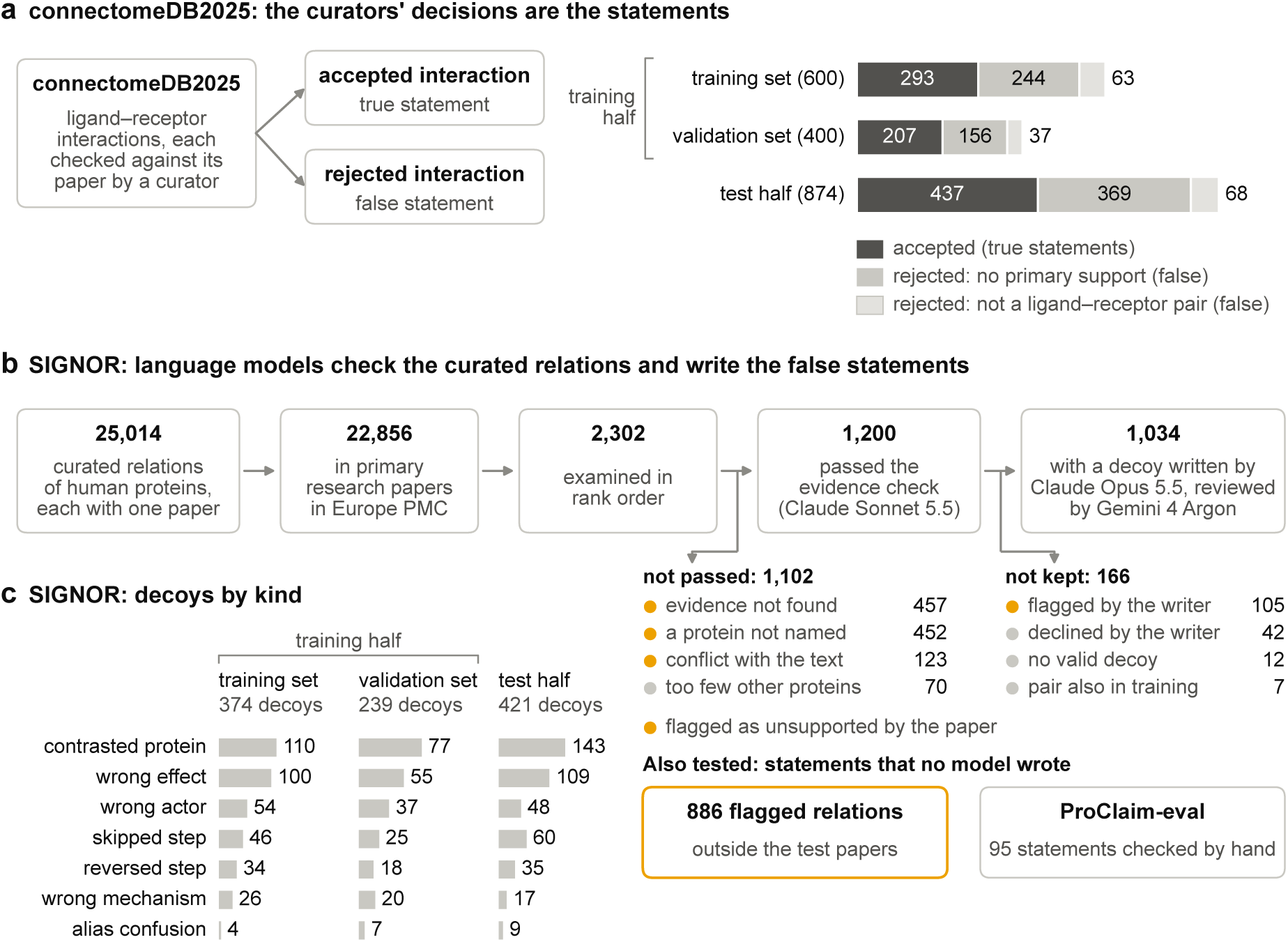
The two benchmarks and their sets. **a**, connectomeDB2025: the interactions its curators accepted are the true statements and those they rejected are the false ones (Methods, section 1.3). Bars, statements in the training set and the validation set, which together are the training half, and in the test half, by the curators’ decision. **b**, SIGNOR: curated relations left after each step of the pipeline (Methods, section 1.1). Relations are examined in rank order until 1,200 pass the evidence check, at most one per paper (2,302 relations from 1,491 papers examined); a language model then writes a decoy for each, and a model from another family reviews it. Below, what each of the last two steps did not keep, by reason; amber, relations flagged as unsupported by their paper. The 886 flagged relations outside the test papers (Methods, section 1.1) and the 95 ProClaim-eval statements (Methods, section 1.2) are tested separately. **c**, The decoys of the 1,034 SIGNOR papers by kind, in each set; every paper gives one true statement and one decoy. Bars, share of the set’s decoys; numbers, decoys.

**Supplementary Fig. 3:**
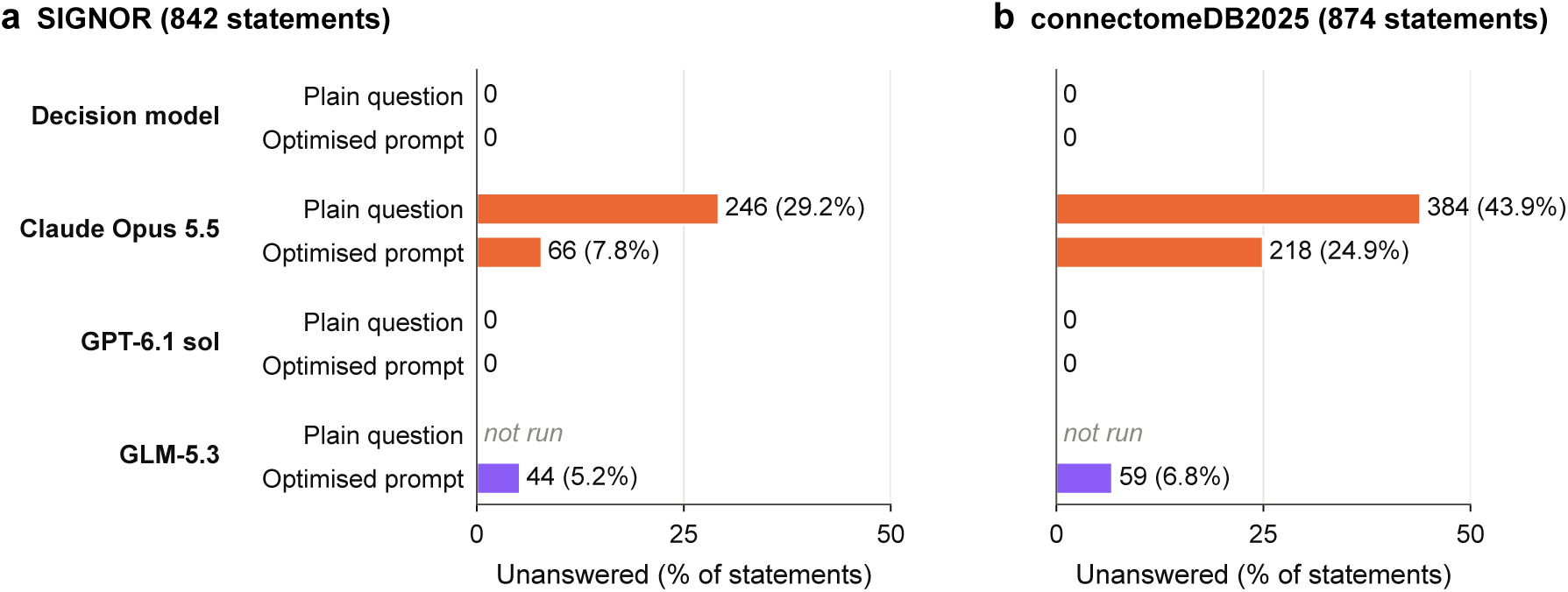
Test statements left unanswered. Statements without a usable verdict in the SIGNOR (**a**) and connectomeDB2025 (**b**) test halves, by model and prompt: the plain question and the optimised prompt (on connectomeDB2025, the guideline prompt on MedCPT passages). Claude Opus 5.5 declined them, except one reply on connectomeDB2025 that gave no valid answer; GLM-5.3 reached its output limit while still reasoning, and ran only the optimised prompt. The decision model returns a probability for every statement, and GPT-6.1 sol answered every one. Unanswered statements count as wrong in every comparison of accuracy. When we sent the 283 statements that Claude Opus 5.5 had declined with the optimised prompt a second time, it declined 234 again, each with the refusal category for biological content, and answered 49; these answers are used nowhere. Supplementary Fig. 4 compares the four models on the statements Claude Opus 5.5 answered. Supplementary Note 4 gives how many of the unanswered statements were true, and compares each model with the decision model on the statements it answered.

**Supplementary Fig. 4:**
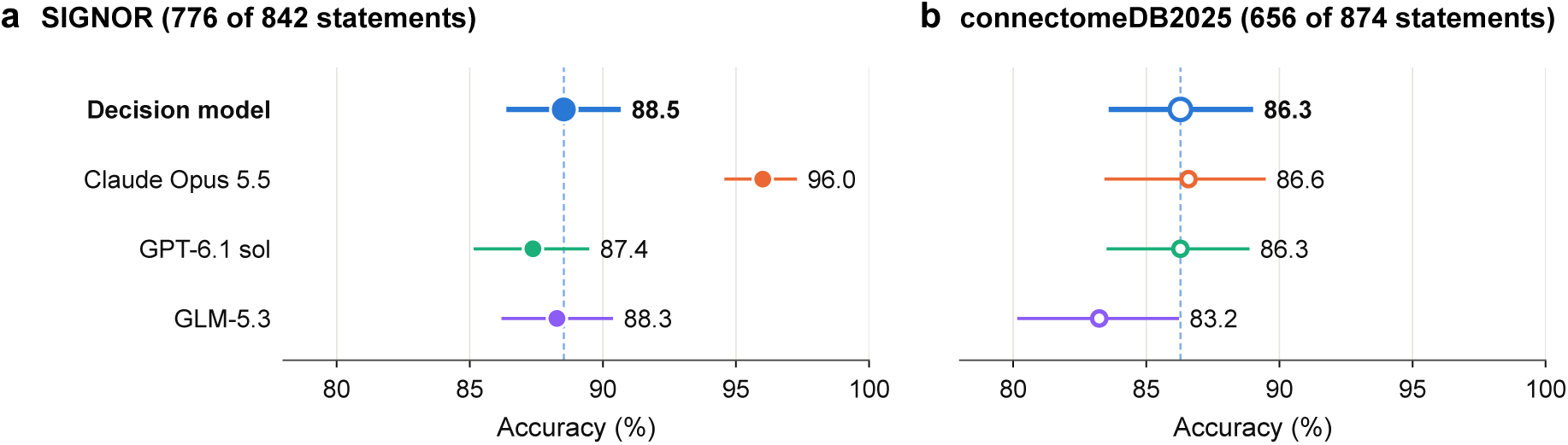
Accuracy on the test statements that Claude Opus 5.5 answered. The decision model and the three language models, each with the optimised prompt, on the 776 of the 842 SIGNOR (**a**) and the 656 of the 874 connectomeDB2025 (**b**) test statements for which Claude Opus 5.5 gave a verdict, so that all four are compared on the same statements; GLM-5.3 left 41 and 40 of them unanswered, which count as wrong. Bars, 95% confidence intervals (Methods, section 7); dashed lines, the decision model’s accuracy.

**Supplementary Fig. 5:**
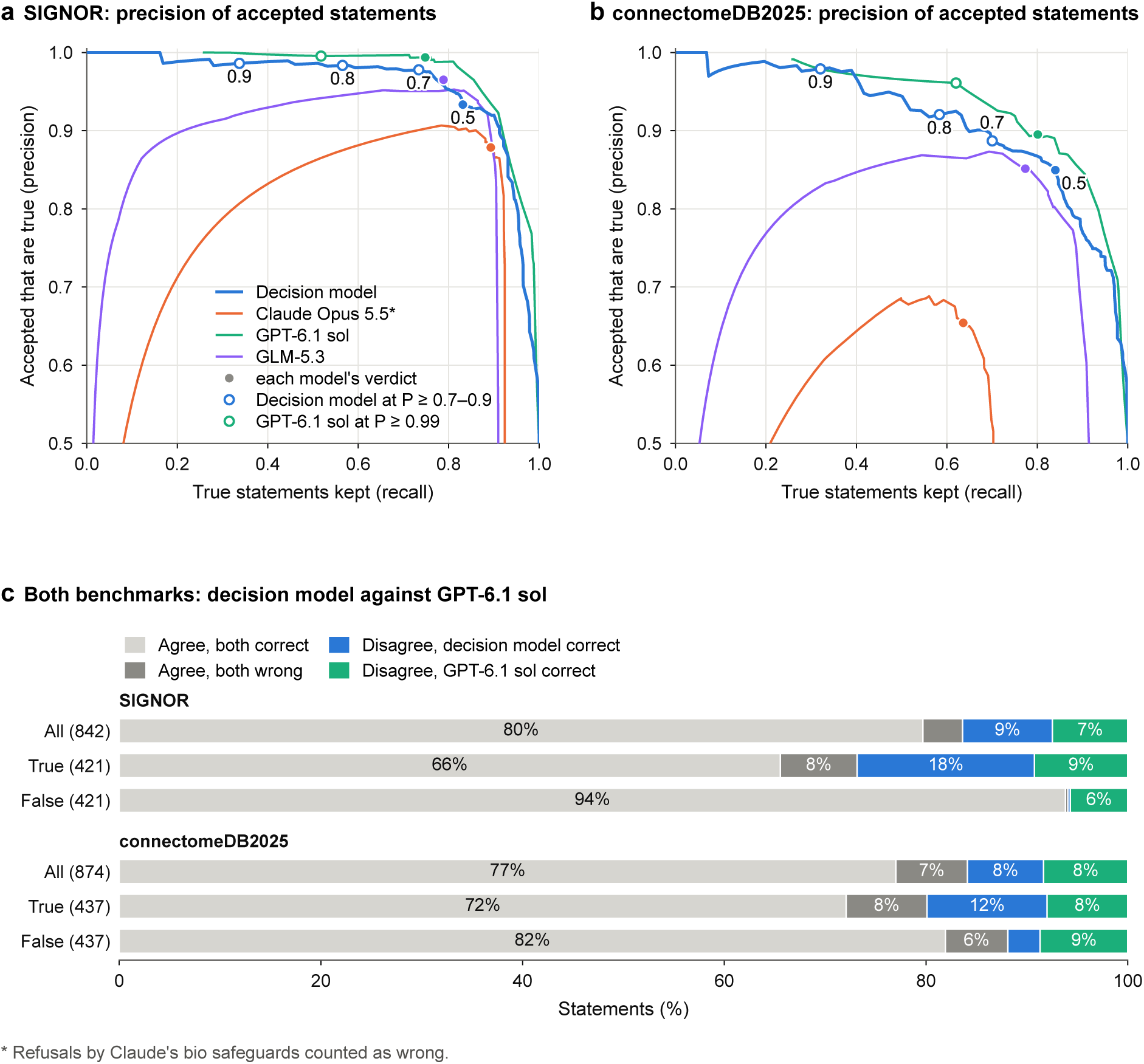
Acceptance thresholds and agreement on the test halves of both benchmarks. **a,b**, Share of accepted statements that are true against share of true statements kept, as the acceptance threshold rises, on SIGNOR (**a**) and connectomeDB2025 (**b**), each model with the optimised prompt; open circles, the decision model at 0.7, 0.8, and 0.9 and GPT-6.1 sol at 0.99; dots, each model’s verdicts. Unanswered statements count as wrong at every threshold. **c**, Verdicts of the decision model and GPT-6.1 sol on the same statements: all, true, and false statements of each benchmark’s test half. The two gave the same verdict on 84% of the statements of each half. The two models at the same share of true statements kept are compared in Supplementary Note 5.

**Supplementary Fig. 6:**
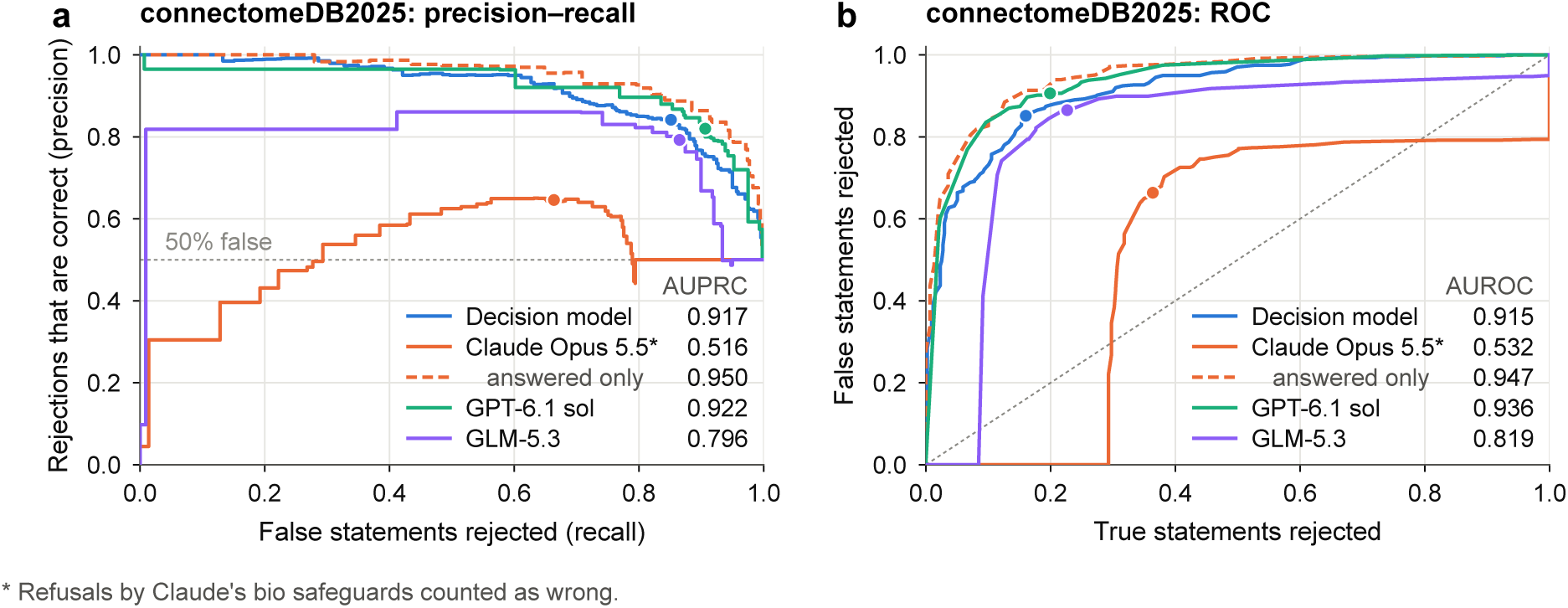
Rejecting false statements on connectomeDB2025. All models used the optimised prompt. Precision–recall (**a**) and ROC (**b**) curves show how well each model’s probability separates false from true statements in the connectomeDB2025 test half. The dot on each curve marks the model’s verdicts, and dotted lines mark rejection at random. Unanswered statements count as wrong (Methods, section 6); the dashed curve shows Claude Opus 5.5 on only the statements it answered.

**Supplementary Fig. 7:**
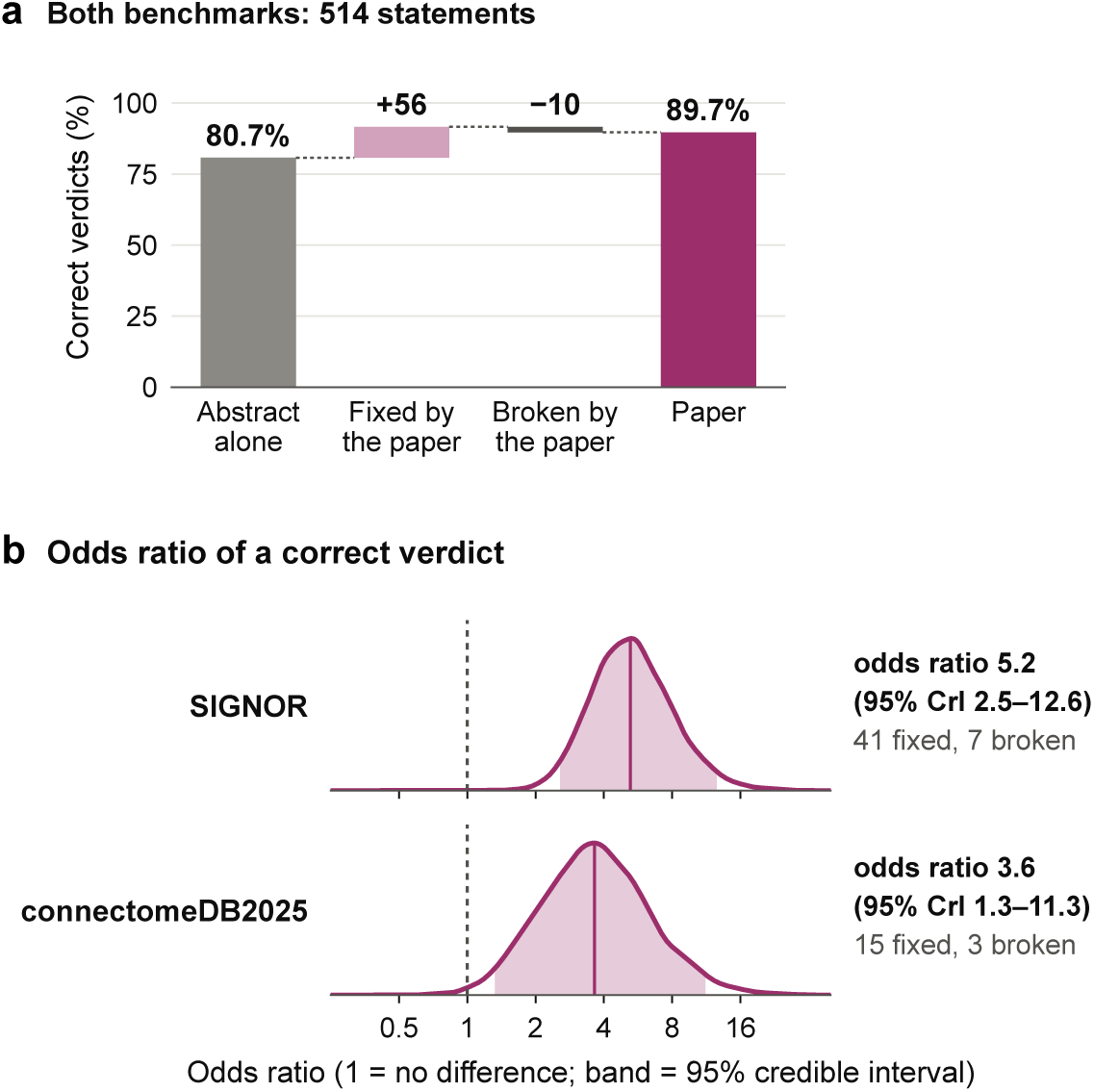
Reading the paper rather than its abstract. Test statements whose paper has an open-access full text (370 for SIGNOR and 144 for connectomeDB2025), each judged twice by the decision model with the optimised prompt: on the title and abstract alone, and with passages retrieved from the paper. **a**, Share of correct verdicts with the abstract alone and with the paper on both benchmarks together, with the verdicts the paper fixed (wrong to correct) and broke (correct to wrong). **b**, Odds ratio of a correct verdict with the paper against the abstract alone, on each benchmark: posterior distribution; line, median; shaded, 95% credible interval; beside it, the verdicts fixed and broken (Supplementary Note 9). Fig. 2c shows each benchmark without the 185 synthetic false statements of SIGNOR.

**Supplementary Fig. 8:**
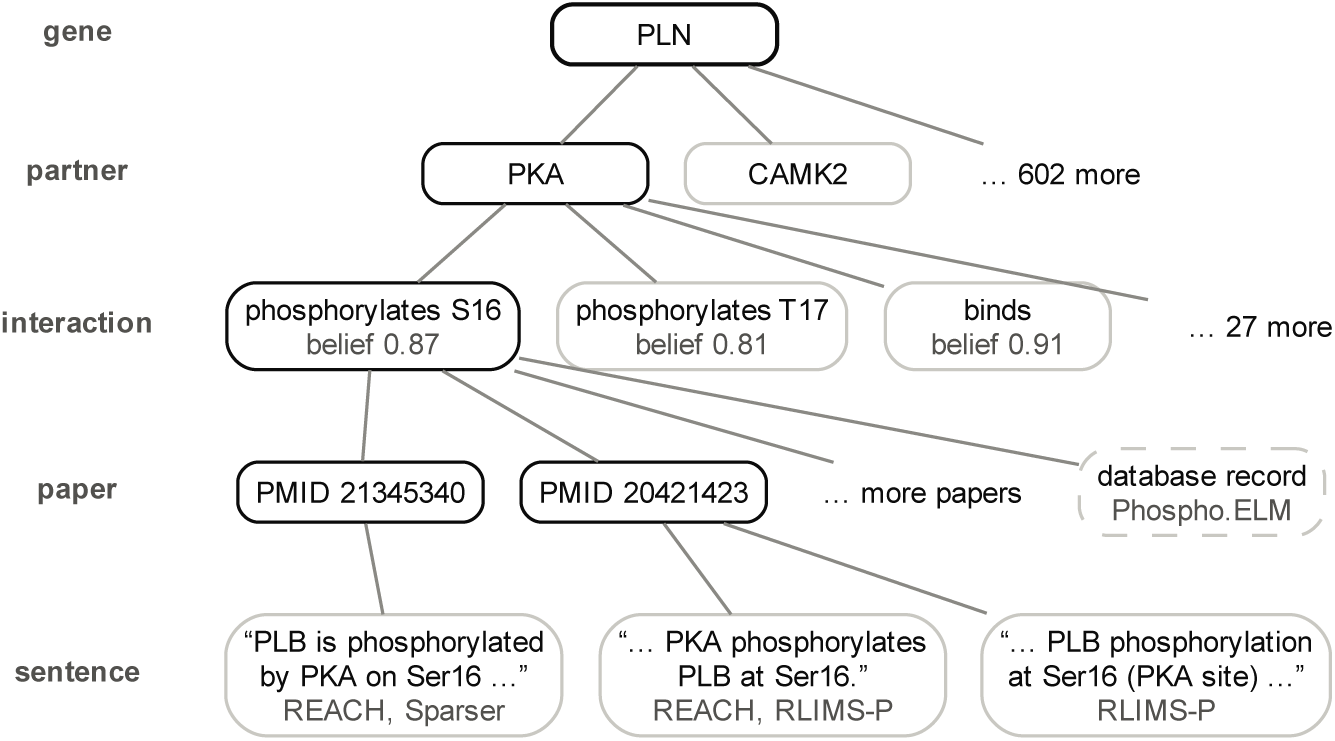
How INDRA’s data are structured. A gene (here PLN) has partners (here PKA, one of 604), each partner has interactions, which INDRA calls statements (30 for PKA), and each interaction has the papers whose sentences readers extracted it from, and any records from curated databases. A paper can give several sentences, and a sentence can be read by more than one reader (grey). Sentences shortened.

**Supplementary Fig. 9:**
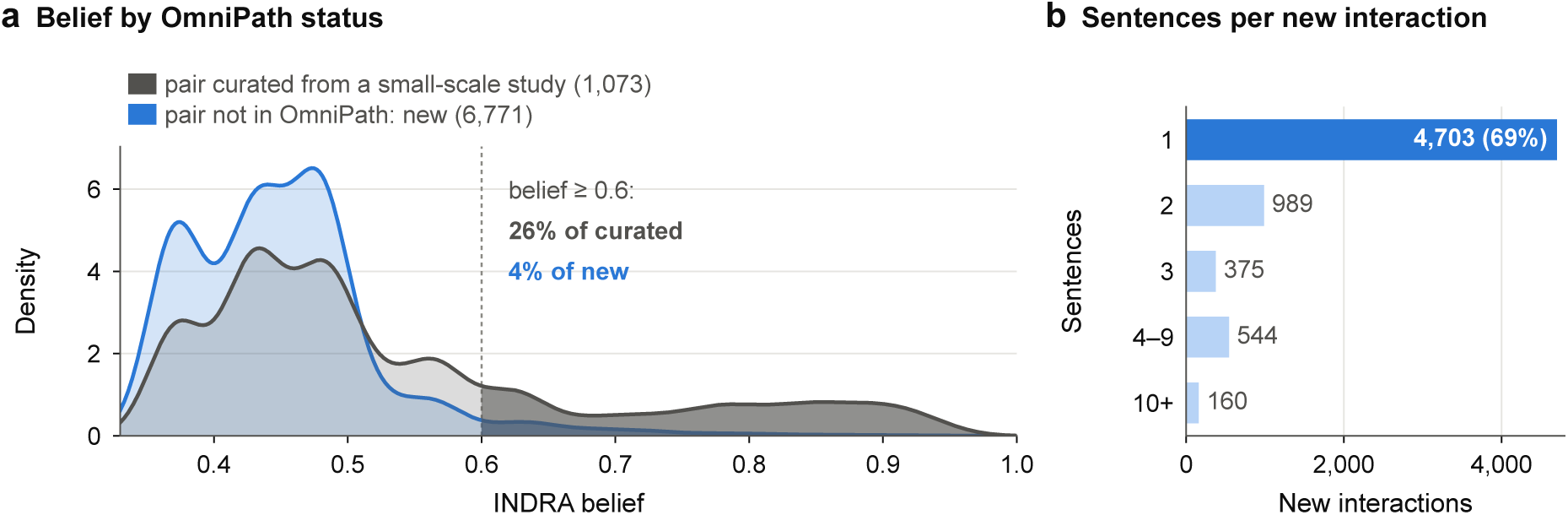
INDRA belief favours curated pairs, and most new interactions rest on a single sentence. **a**, For phospholamban (PLN) and ten randomly sampled genes, the INDRA belief of the interactions whose pair is curated (listed by a curation resource in OmniPath that cites a small-scale study for it; 1,073) and of the new interactions, whose pair OmniPath does not list (6,771; Methods, section 9.4): kernel density estimates (bandwidth 0.02, each of area 1), the part at or above 0.6 shaded. Of the 8,616 interactions with at least one checked sentence whose partners are all genes or families, the 772 whose pair OmniPath lists without curation are not shown. **b**, The new interactions by the number of their text-mined sentences that the decision model checked (at most 10 per interaction, so 10+ holds those with 10 or more). Fig. 2d,e compares belief with the decision model’s probability on the new interactions that a domain expert judged.

**Supplementary Fig. 10:**
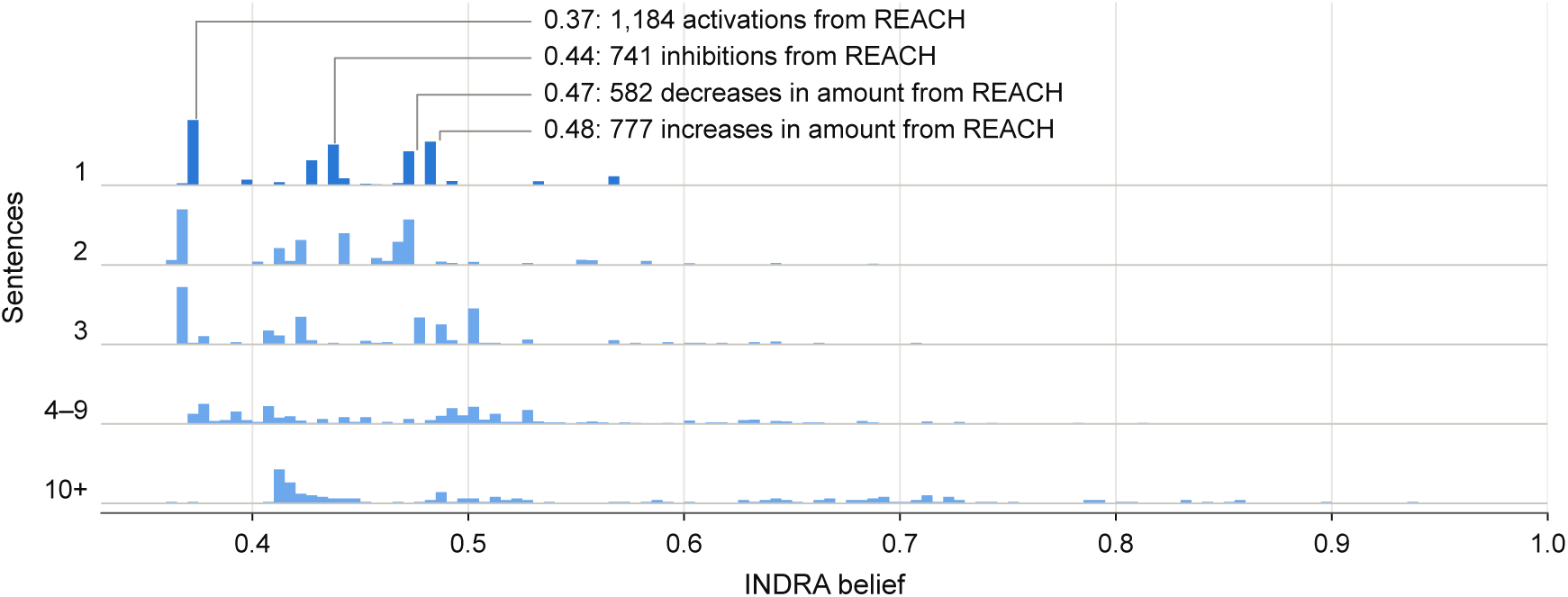
Belief of the new interactions, by number of sentences. For phospholamban (PLN) and ten randomly sampled genes, the belief of the new interactions (6,771; Methods, section 9.4) with 1, 2, 3, 4 to 9, and 10 or more text-mined sentences that the decision model checked (at most 10 per interaction; Supplementary Fig. 9b): histograms with bins of 0.005, each bar the share of its row, on one scale for all rows. Labels, the four most common values among the single-sentence interactions, each with the number of interactions at it, their type, and the reader that extracted them; each value holds 92–96% of the single-sentence interactions of that type and reader.

**Supplementary Fig. 11:**
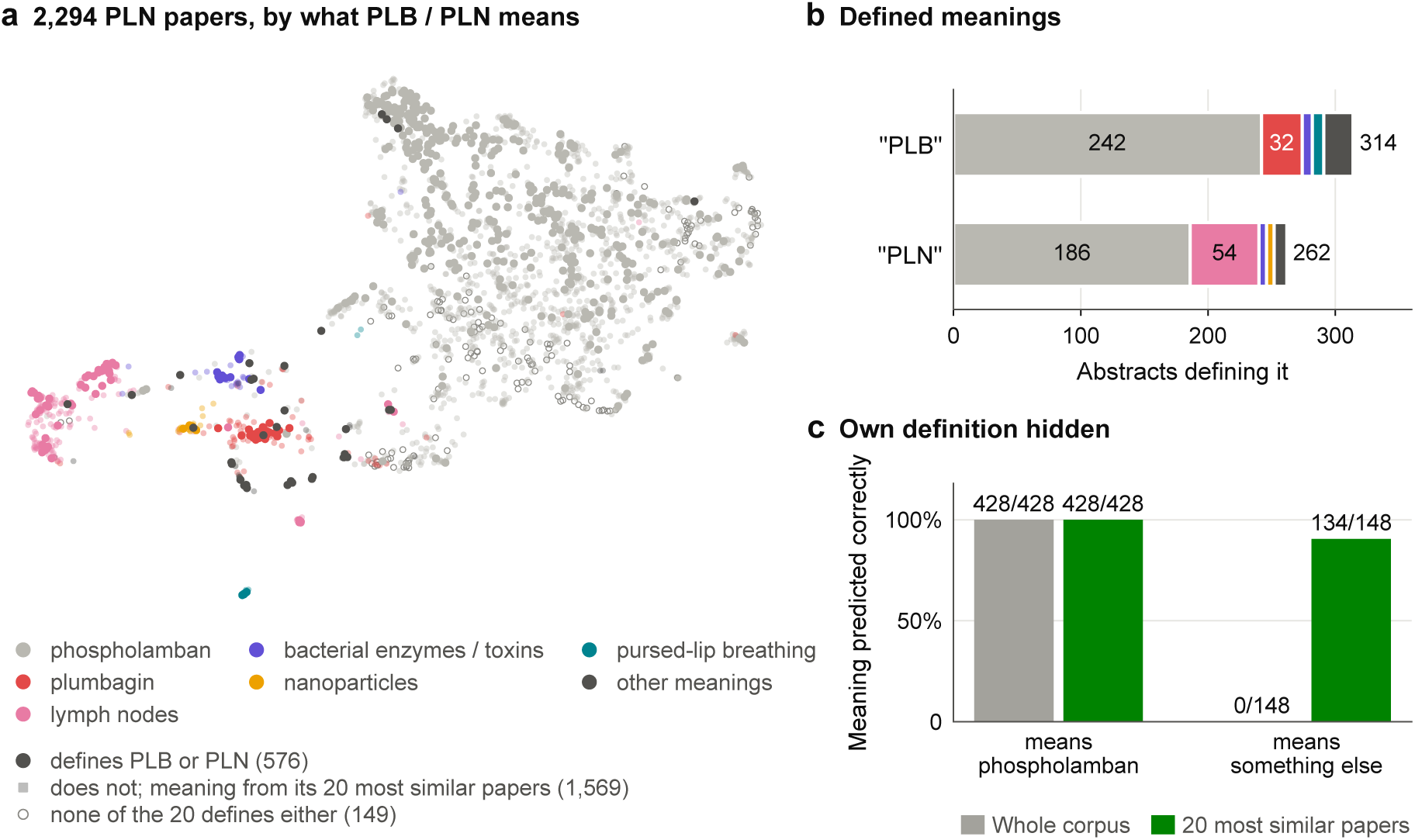
A gene’s literature tells what its abbreviations mean. **a**, The 2,294 papers with INDRA evidence for PLN (text-mined or database), placed by the similarity of their titles, abstracts, and MeSH headings (a two-dimensional UMAP projection^42^, for display only). Filled, the 576 papers whose title or abstract defines PLB or PLN, coloured by the meaning defined; pale, the 1,569 that define neither, coloured by the meaning their 20 most similar papers define most often, which is what the decision model is told (Methods, section 9.3); open, the 149 for which none of the 20 defines either. **b**, Titles and abstracts that define “PLB” (314) and “PLN” (262), by meaning; colours as in **a**, dark grey other meanings. **c**, The 576 defining papers with their own definition hidden: how often the meaning is given correctly by the commonest definition over all the papers and by the 20 most similar papers, for papers in which the abbreviation means phospholamban (428) and something else (148).

**Supplementary Fig. 12:**
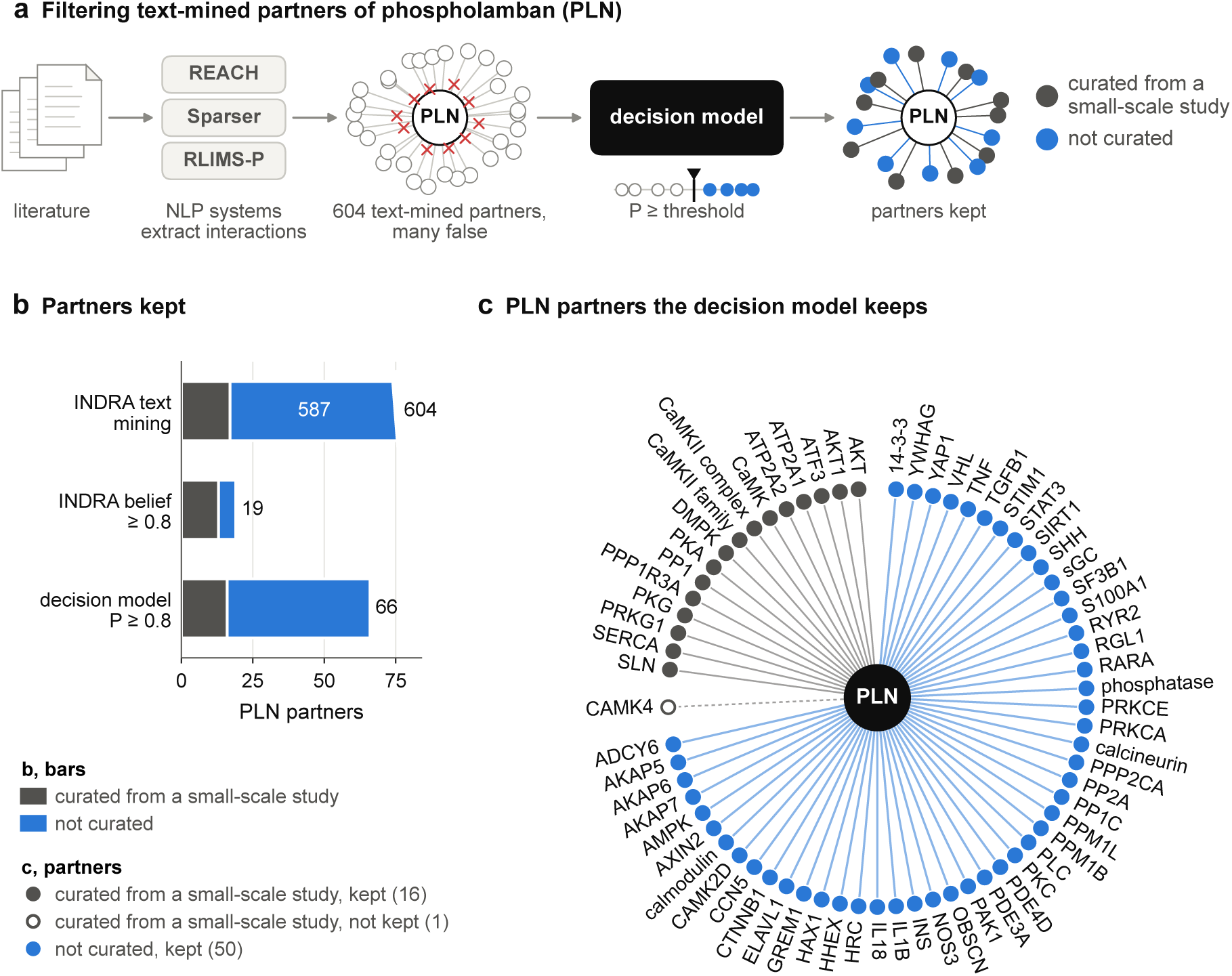
The decision model extends the curated partners of PLN. **a**, The check applied to the text-mined partners of phospholamban (PLN): the decision model keeps the interactions whose probability reaches the threshold; networks are schematic. **b**, PLN partners, curated (listed by a curation resource in OmniPath that cites a small-scale study for them; Methods, section 9.4) or not: all 604 that INDRA text-mined, those with an interaction of belief ≥ 0.8, and those with a sentence the decision model accepts at ≥ 0.8. **c**, Partners the decision model keeps, and curated partners it does not keep. In **b** and **c** the decision model uses paper facts and similar papers, on each interaction’s first 10 text-mined sentences. Families and their members (for example PP1, PP1C, and PPP1CA) count as separate partners; merged, the decision model keeps 52 groups: all 9 curated and 43 not curated.

**Supplementary Fig. 13:**
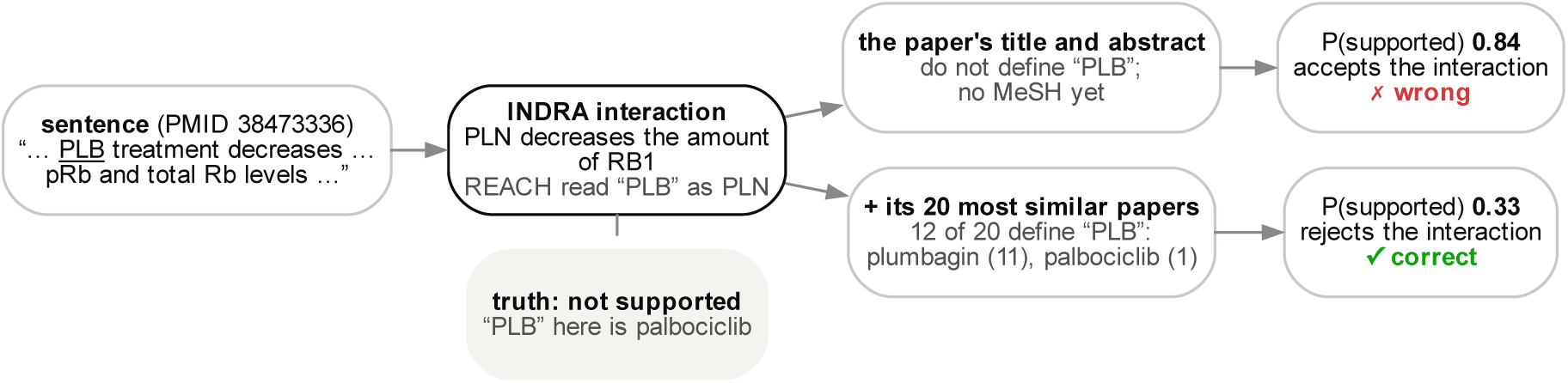
Verifying a text-mined interaction: a selected example. REACH read “PLB” in this sentence as PLN, but here it means palbociclib, so the interaction is not supported. Given facts from the paper’s title and abstract alone, which do not define PLB, the decision model accepts the interaction; told that 12 of the paper’s 20 most similar papers among PLN’s papers define PLB, 11 as plumbagin and one as palbociclib, it rejects it. Sentence shortened.

**Supplementary Fig. 14:**
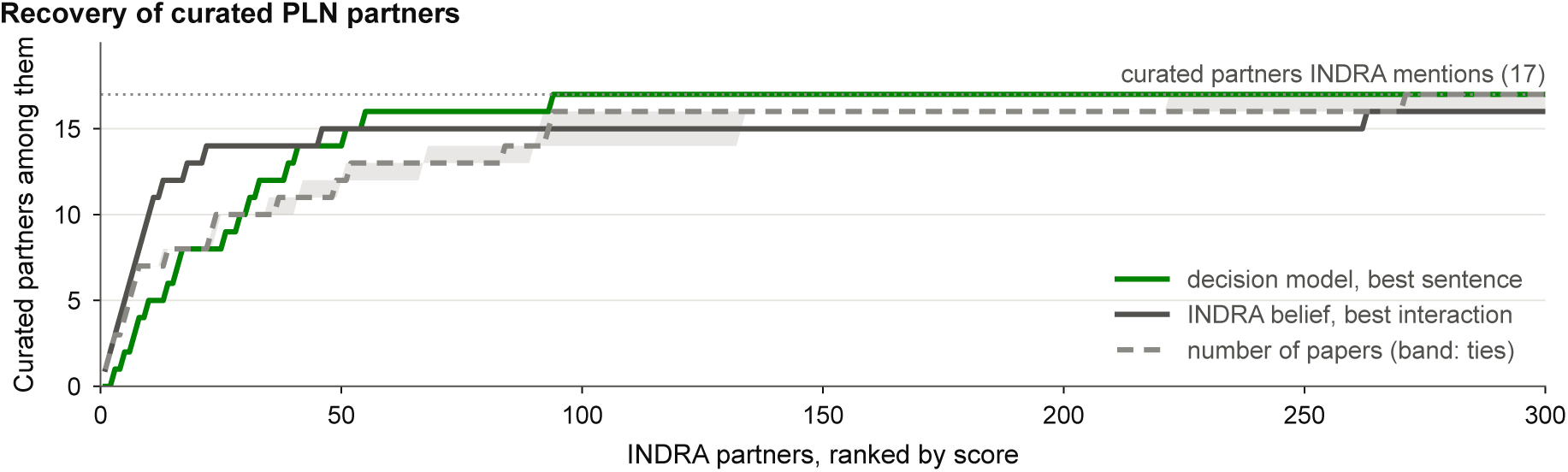
Recovery of curated PLN partners along each ranking. Curated partners (Methods, section 9.4) among INDRA’s 604 PLN partners as they are ranked by best decision-model probability (paper facts and similar papers), best belief, or number of papers with a checked sentence (band, range over orderings of tied paper counts). Ties are broken by name.

**Supplementary Fig. 15:**
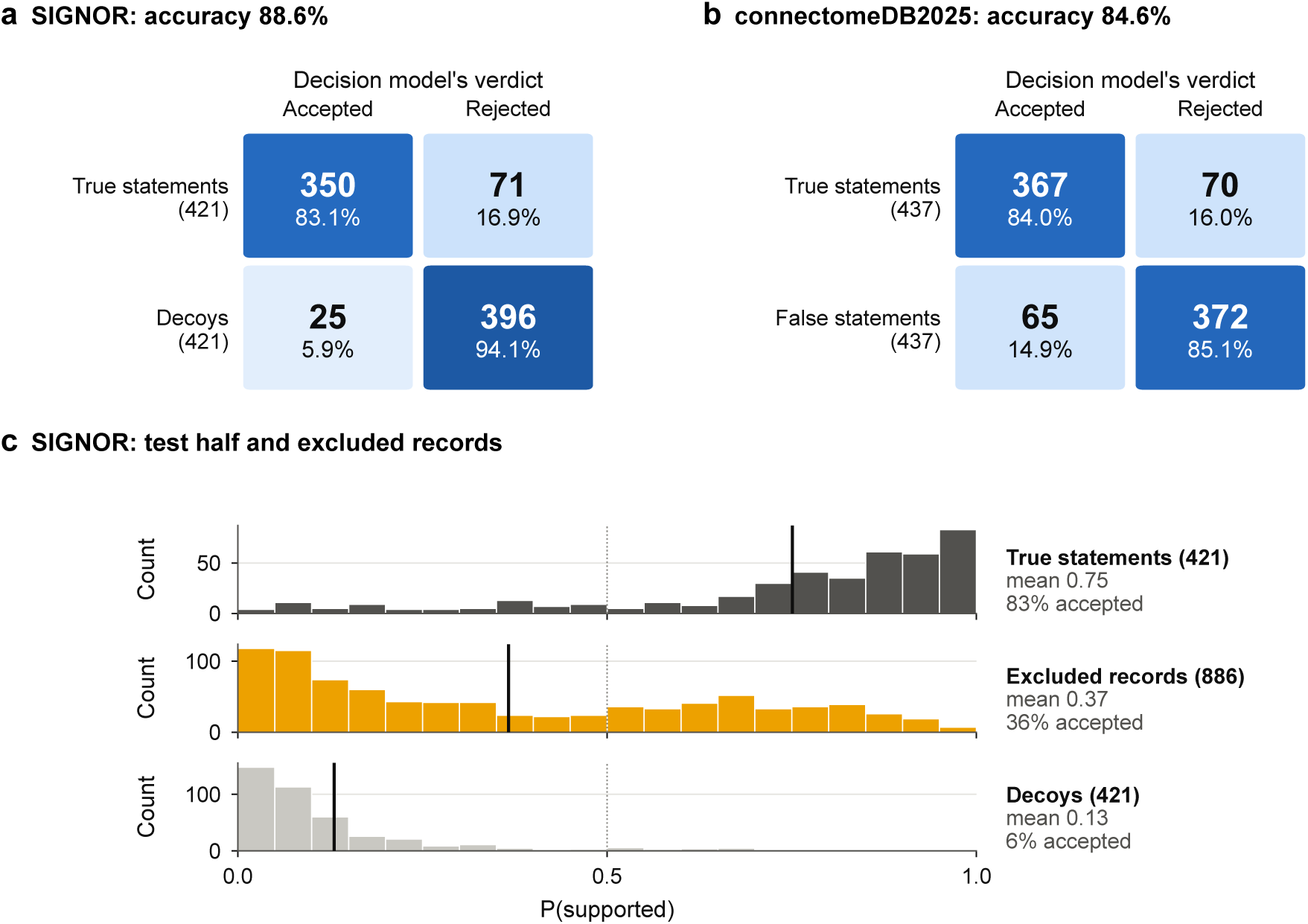
The decision model’s verdicts on written decoys, curators’ rejections, and unsupported curated records. **a,b**, Verdicts with the optimised prompt on the SIGNOR (**a**) and connectomeDB2025 (**b**) test halves; count and share of each row. **c**, P(supported) for the true statements and decoys of the SIGNOR test half and for 886 curated SIGNOR records that the pipeline’s language models found unsupported by their paper (excluded records; Methods, section 1.1). Solid line, the group’s mean; beside each histogram, its mean and share accepted; dotted line, acceptance threshold.

## Supplementary Tables

**Supplementary Table 1:** Other decision models on the test halves. Top, accuracy of each prompt with GLiDE v1.2, the decision model used in this study, and with two other open-weight decision models, and each model’s difference from GLiDE on the same prompt, paired by statement (points). Middle, the steps of the prompt within each model. Bottom, with the optimised prompt: the paper against the abstract alone on the statements whose paper has a full text; rejection of false statements on connectomeDB2025, by area under the precision–recall curve and at two acceptance thresholds; and the confidence of the verdicts, the probability each model gave its own verdict, with how often they were correct. On connectomeDB2025 the optimised prompt is the guideline prompt on MedCPT passages. For the plain question and the guideline prompt, full texts over a model’s input limit were cut to fit (Methods, section 3.1). Every model answered every statement. A verdict is fixed when it is wrong with the abstract alone and correct with the paper, and broken when the reverse; the confidence row covers the test halves of both benchmarks together. In grey, where given, 95% intervals from a bootstrap over papers.

|  | GLiDE | mammoth-1 |  | pplx-decider-v1.1 |  |
| Prompt | Accuracy (%) | Accuracy (%) | Difference | Accuracy (%) | Difference |
|---|---|---|---|---|---|
| *SIGNOR* |  |  |  |  |  |
| Plain question | 86.1 84.0–88.2 | 88.0 86.0–90.0 | +1.9 0.1–3.7 | 85.9 83.6–88.1 | −0.2 −2.1–1.7 |
| Guideline prompt | 85.9 83.7–88.0 | 89.0 86.9–91.0 | +3.1 1.3–4.9 | 85.4 83.1–87.6 | −0.5 −2.5–1.4 |
| Guideline, MedCPT | 85.9 83.7–88.0 | 88.7 86.7–90.6 | +2.9 1.2–4.6 | 86.3 84.2–88.5 | +0.5 −1.3–2.1 |
| Optimised prompt | 88.6 86.5–90.7 | 90.9 89.0–92.6 | +2.3 0.4–4.2 | 88.1 85.9–90.3 | −0.5 −2.0–1.1 |
| Optimised prompt, abstract alone | 84.6 82.2–86.8 | 87.3 85.2–89.3 | +2.7 0.7–4.9 | 84.0 81.6–86.3 | −0.6 −2.4–1.2 |
| *connectomeDB2025* |  |  |  |  |  |
| Plain question | 81.1 78.3–83.8 | 81.4 78.6–84.0 | +0.2 −1.8–2.4 | 79.6 76.8–82.4 | −1.5 −3.2–0.3 |
| Guideline prompt | 84.2 81.6–86.6 | 84.9 82.3–87.3 | +0.7 −1.4–2.9 | 82.4 79.6–84.9 | −1.8 −3.2–−0.5 |
| Guideline, MedCPT | 84.6 82.0–87.0 | 84.3 81.7–86.8 | −0.2 −2.3–1.9 | 82.6 79.8–85.2 | −1.9 −3.4–−0.6 |
| Guideline, abstract alone | 83.2 80.4–85.7 | 84.1 81.4–86.7 | +0.9 −1.2–3.1 | 82.0 79.2–84.7 | −1.1 −2.5–0.1 |
| Difference in accuracy (points) | GLiDE | mammoth-1 | pplx-decider-v1.1 |  |  |
| *SIGNOR* |  |  |  |  |  |
| Rules: guideline prompt − plain question | −0.2 −2.0–1.5 | +1.0 −0.6–2.4 | −0.5 −2.6–1.5 |  |  |
| Passages: MedCPT passages − full text | +0.0 −0.7–0.7 | −0.2 −1.2–0.7 | +1.0 −0.1–2.0 |  |  |
| Fix: optimised − guideline, MedCPT | +2.7 1.4–4.2 | +2.1 1.0–3.4 | +1.8 0.6–3.0 |  |  |
| Optimised prompt − plain question | +2.5 0.4–4.5 | +2.9 1.0–4.8 | +2.3 0.0–4.5 |  |  |
| Paper − abstract alone | +4.0 2.6–5.6 | +3.6 2.1–5.1 | +4.2 2.6–5.7 |  |  |
| *connectomeDB2025* |  |  |  |  |  |
| Rules: guideline prompt − plain question | +3.1 0.7–5.5 | +3.5 0.8–6.3 | +2.7 0.1–5.2 |  |  |
| Passages: MedCPT passages − full text | +0.3 −0.1–0.9 | −0.6 −1.1–−0.1 | +0.2 −0.5–0.9 |  |  |
| Optimised prompt − plain question | +3.4 0.9–5.8 | +3.0 0.1–5.7 | +3.0 0.4–5.5 |  |  |
| Paper − abstract alone | +1.4 0.5–2.3 | +0.2 −0.9–1.4 | +0.6 −0.6–1.6 |  |  |
| Optimised prompt | GLiDE | mammoth-1 | pplx-decider-v1.1 |  |  |
| *SIGNOR, the 370 statements whose paper has a full text* |  |  |  |  |  |
| Accuracy, abstract alone → paper (%) | 82.4 → 91.6 | 84.6 → 92.7 | 82.4 → 91.9 |  |  |
| Verdicts the paper fixed, broke | 41, 7 | 38, 8 | 40, 5 |  |  |
| *connectomeDB2025, the 144 statements whose paper has a full text* |  |  |  |  |  |
| Accuracy, abstract alone → paper (%) | 76.4 → 84.7 | 81.2 → 82.6 | 78.5 → 81.9 |  |  |
| Verdicts the paper fixed, broke | 15, 3 | 12, 10 | 13, 8 |  |  |
| *connectomeDB2025, rejecting false statements* |  |  |  |  |  |
| AUPRC | 0.917 0.892–0.939 | 0.929 0.906–0.947 | 0.909 0.884–0.932 |  |  |
| P(supported) ≥ 0.5: accepted that are true, true kept (%) | 85, 84 | 83, 86 | 82, 83 |  |  |
| P(supported) ≥ 0.8: accepted that are true, true kept (%) | 92, 58 | 93, 55 | 88, 72 |  |  |
| *Confidence, both benchmarks* |  |  |  |  |  |
| Mean confidence, accuracy | 0.85, 0.87 | 0.84, 0.88 | 0.90, 0.85 |  |  |
| Confidence ≥ 0.95: share of verdicts, correct (%) | 27, 98 | 24, 99 | 51, 96 |  |  |
| Confidence < 0.7: share of verdicts, correct (%) | 15, 61 | 17, 64 | 10, 55 |  |  |

**Supplementary Table 2:** The decision model and the three language models on the ProClaim-eval SIGNOR statements. Statements judged correctly, number and share, with the 95% interval of the share from a bootstrap over papers, in grey; a statement left unanswered counts as wrong (Claude Opus 5.5 declined them, except one reply to the optimised prompt without a valid answer; GLM-5.3 reached its output limit). Difference: accuracy minus that of the decision model with the optimised prompt, paired by statement. Asterisk, the prompt a model has in Fig. 1a,b: for a language model, the more accurate of the two, the optimised prompt in a tie (Methods, section 6). Rejecting every statement scores 61.1%.

| Model | Prompt | True (*n* = 37) | False (*n* = 58) | All (*n* = 95) | Unanswered | Correct of those answered | Difference (points) |
|---|---|---|---|---|---|---|---|
| Decision model | Plain question | 13 (35.1) 21.6–51.4 | 55 (94.8) 88.9–100.0 | 68 (71.6) 63.5–79.1 | 0 | 68 of 95 (71.6) | −7.4 −15.0–0.0 |
|  | Optimised prompt<sup>*</sup> | 21 (56.8) 40.5–73.0 | 54 (93.1) 86.0–98.4 | 75 (78.9) 70.5–86.8 | 0 | 75 of 95 (78.9) | – |
| GPT-6.1 sol | Plain question<sup>*</sup> | 23 (62.2) 45.9–78.4 | 54 (93.1) 86.2–98.4 | 77 (81.1) 73.2–88.4 | 0 | 77 of 95 (81.1) | +2.1 −7.0–11.2 |
|  | Optimised prompt | 16 (43.2) 27.0–59.5 | 54 (93.1) 86.2–98.4 | 70 (73.7) 65.6–81.4 | 0 | 70 of 95 (73.7) | −5.3 −13.7–3.1 |
| Claude Opus 5.5 | Plain question<sup>*</sup> | 20 (54.1) 37.8–70.3 | 49 (84.5) 74.5–93.1 | 69 (72.6) 62.8–81.2 | 8 | 69 of 87 (79.3) | −6.3 −15.6–2.9 |
|  | Optimised prompt | 30 (81.1) 67.6–94.6 | 37 (63.8) 50.0–78.2 | 67 (70.5) 58.3–81.8 | 7 | 67 of 88 (76.1) | −8.4 −21.9–4.9 |
| GLM-5.3 | Plain question | 15 (40.5) 24.3–56.8 | 54 (93.1) 85.5–98.4 | 69 (72.6) 64.8–80.4 | 2 | 69 of 93 (74.2) | −6.3 −13.4–1.0 |
|  | Optimised prompt<sup>*</sup> | 19 (51.4) 35.1–67.6 | 50 (86.2) 75.4–95.0 | 69 (72.6) 63.8–81.2 | 8 | 69 of 87 (79.3) | −6.3 −16.0–3.2 |

**Supplementary Table 3:**
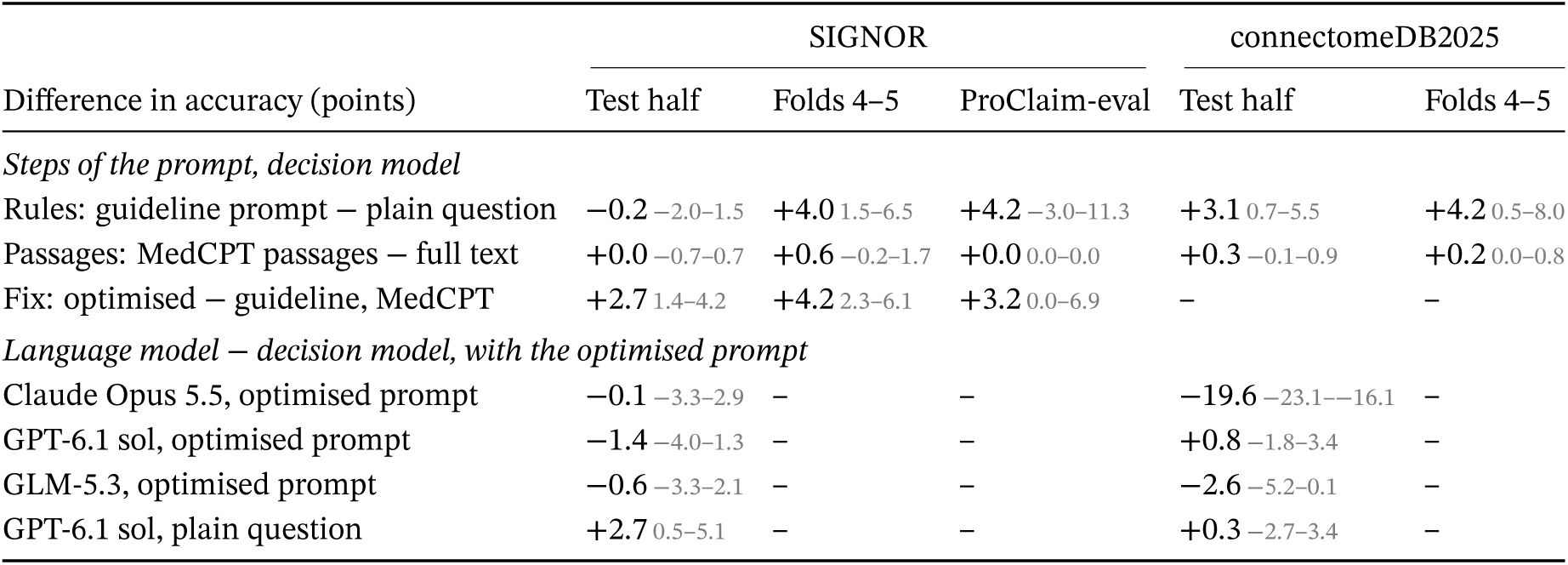
Paired differences in accuracy. Points, with 95% intervals from a bootstrap over papers, in grey. Top, each step of the decision model’s prompt, on the test halves, on the validation sets (training folds 4–5), and on the 95 ProClaim-eval statements; on connectomeDB2025 none of the fixes tested passed validation. Bottom, each language model, with the prompt named in its row, minus the decision model with the optimised prompt; for the language models, the test halves only (ProClaim-eval in Supplementary Table 2), and a statement they left unanswered counts as wrong.

|  | SIGNOR |  |  | connectomeDB2025 |  |
| Difference in accuracy (points) | Test half | Folds 4–5 | ProClaim-eval | Test half | Folds 4–5 |
|---|---|---|---|---|---|
| *Steps of the prompt, decision model* |  |  |  |  |  |
| Rules: guideline prompt − plain question | −0.2 −2.0–1.5 | +4.0 1.5–6.5 | +4.2 −3.0–11.3 | +3.1 0.7–5.5 | +4.2 0.5–8.0 |
| Passages: MedCPT passages − full text | +0.0 −0.7–0.7 | +0.6 −0.2–1.7 | +0.0 0.0–0.0 | +0.3 −0.1–0.9 | +0.2 0.0–0.8 |
| Fix: optimised − guideline, MedCPT | +2.7 1.4–4.2 | +4.2 2.3–6.1 | +3.2 0.0–6.9 | – | – |
| *Language model − decision model, with the optimised prompt* |  |  |  |  |  |
| Claude Opus 5.5, optimised prompt | −0.1 −3.3–2.9 | – | – | −19.6 −23.1–−16.1 | – |
| GPT-6.1 sol, optimised prompt | −1.4 −4.0–1.3 | – | – | +0.8 −1.8–3.4 | – |
| GLM-5.3, optimised prompt | −0.6 −3.3–2.1 | – | – | −2.6 −5.2–0.1 | – |
| GPT-6.1 sol, plain question | +2.7 0.5–5.1 | – | – | +0.3 −2.7–3.4 | – |

**Supplementary Table 4:** Every model and prompt on the validation folds and the test halves. Scores with rejection as the positive class, as in Supplementary Fig. 6: sensitivity, false statements rejected (SIGNOR’s decoys, connectomeDB2025’s curator rejections); specificity, true statements accepted; precision, rejected statements that are false; AUPRC, area under the precision–recall curve of rejection (statements ranked by 1 − *P*); AUROC; Brier score, summed over the two labels (0 best, 2 worst). Validation: the validation sets (training folds 4–5), on which every fix was judged, so their scores are optimistic; only the decision model was run on them. On connectomeDB2025 the loop kept no fix, so the optimised prompt is the guideline prompt on MedCPT passages. A statement a model left unanswered (Supplementary Fig. 3) is wrong at every threshold. After each value, in grey, its 95% interval from a bootstrap over papers. In each block and column, the best value is in bold and the second best underlined.

| Model | Prompt | Accuracy (%) | Sensitivity (%) | Specificity (%) | Precision (%) | AUPRC | AUROC | Brier |
|---|---|---|---|---|---|---|---|---|
| **SIGNOR** |  |  |  |  |  |  |  |  |
| *Validation: training folds 4–5, 478 statements* |  |  |  |  |  |  |  |  |
| Decision model | Plain question | 82.8 79.5–86.0 | 95.8 93.3–97.9 | 69.9 64.0–75.7 | 76.1 72.6–79.9 | 0.915 0.885–0.945 | 0.931 0.908–0.952 | 0.248 0.209–0.289 |
|  | Guideline prompt | 86.8 83.9–89.7 | **97.5** 95.4–99.2 | 76.2 70.7–81.6 | 80.3 76.9–84.2 | 0.930 0.893–0.966 | 0.952 0.933–0.969 | 0.211 0.177–0.247 |
|  | Guideline, MedCPT | 87.4 84.7–90.2 | **97.5** 95.4–99.2 | 77.4 72.4–82.8 | 81.2 77.8–84.9 | 0.929 0.891–0.967 | 0.952 0.934–0.969 | 0.208 0.175–0.243 |
|  | Optimised prompt | **91.6** 89.3–93.9 | 97.1 95.0–98.7 | **86.2** 82.0–90.4 | **87.5** 84.2–91.0 | **0.941** 0.903–0.979 | **0.966** 0.950–0.981 | **0.147** 0.118–0.177 |
| *Test half, 842 statements* |  |  |  |  |  |  |  |  |
| Decision model | Plain question | 86.1 84.0–88.2 | 96.7 95.0–98.3 | 75.5 71.5–79.6 | 79.8 77.2–82.6 | 0.923 0.897–0.947 | 0.943 0.927–0.957 | 0.220 0.194–0.248 |
|  | Guideline prompt | 85.9 83.7–88.0 | 96.2 94.3–97.9 | 75.5 71.7–79.3 | 79.7 77.2–82.3 | 0.944 0.926–0.960 | 0.950 0.936–0.963 | 0.204 0.179–0.229 |
|  | Guideline, MedCPT | 85.9 83.7–88.0 | 96.2 94.3–97.9 | 75.5 71.7–79.3 | 79.7 77.2–82.4 | 0.941 0.924–0.957 | 0.949 0.935–0.962 | 0.203 0.179–0.228 |
|  | Optimised prompt | 88.6 86.5–90.7 | 94.1 91.9–96.2 | 83.1 79.6–86.5 | 84.8 82.2–87.6 | 0.950 0.933–0.965 | 0.957 0.942–0.969 | 0.167 0.144–0.191 |
| Claude Opus 5.5 | Plain question | 65.7 61.6–69.4 | 72.0 67.7–76.0 | 59.4 54.4–64.1 | 63.9 60.2–67.4 | 0.522 0.493–0.555 | 0.493 0.438–0.545 | 0.674 0.604–0.751 |
|  | Optimised prompt | 88.5 86.0–90.7 | 87.6 84.3–90.5 | **89.3** 86.2–92.2 | **89.1** 86.1–91.8 | 0.785 0.739–0.834 | 0.845 0.804–0.883 | 0.239 0.198–0.284 |
| GPT-6.1 sol | Plain question | **91.3** 89.5–93.1 | 98.8 97.6–99.8 | 83.8 80.5–87.4 | 86.0 83.5–88.6 | **0.982** 0.972–0.991 | **0.986** 0.979–0.993 | **0.146** 0.116–0.176 |
|  | Optimised prompt | 87.2 85.2–89.2 | **99.5** 98.8–100.0 | 74.8 70.8–78.9 | 79.8 77.3–82.5 | 0.956 0.940–0.970 | 0.971 0.961–0.980 | 0.236 0.197–0.273 |
| GLM-5.3 | Optimised prompt | 88.0 85.9–90.0 | 97.1 95.5–98.6 | 78.9 74.8–82.7 | 82.1 79.5–84.9 | 0.844 0.811–0.878 | 0.878 0.848–0.907 | 0.233 0.197–0.267 |
| **connectomeDB2025** |  |  |  |  |  |  |  |  |
| *Validation: training folds 4–5, 400 statements* |  |  |  |  |  |  |  |  |
| Decision model | Plain question | 79.2 75.1–83.3 | 76.7 70.6–82.9 | 81.6 76.3–87.0 | 79.6 73.3–85.5 | 0.847 0.790–0.896 | 0.864 0.825–0.900 | 0.297 0.250–0.346 |
|  | Guideline prompt | 83.5 79.5–87.1 | **80.8** 74.5–87.2 | 86.0 81.2–90.8 | 84.3 78.7–89.6 | **0.909** 0.873–0.939 | **0.911** 0.880–0.937 | **0.244** 0.204–0.289 |
|  | Guideline, MedCPT | **83.8** 79.7–87.3 | **80.8** 74.5–87.2 | **86.5** 81.6–91.3 | **84.8** 79.2–89.8 | 0.908 0.873–0.939 | 0.910 0.879–0.936 | **0.244** 0.203–0.290 |
| *Test half, 874 statements* |  |  |  |  |  |  |  |  |
| Decision model | Plain question | 81.1 78.3–83.8 | 81.0 76.5–85.0 | 81.2 77.6–84.7 | 81.2 77.2–85.0 | 0.885 0.853–0.914 | 0.884 0.860–0.907 | 0.275 0.244–0.307 |
|  | Guideline prompt | 84.2 81.6–86.6 | 85.4 81.6–88.9 | 83.1 79.6–86.5 | 83.4 79.7–86.8 | 0.913 0.886–0.935 | 0.911 0.890–0.930 | 0.243 0.213–0.276 |
|  | Guideline, MedCPT | 84.6 82.0–87.0 | 85.1 81.4–88.7 | 84.0 80.5–87.2 | 84.2 80.4–87.6 | 0.917 0.892–0.939 | 0.915 0.895–0.933 | **0.237** 0.209–0.268 |
| Claude Opus 5.5 | Plain question | 44.3 40.9–48.0 | 43.9 38.2–49.3 | 44.6 40.0–49.2 | 44.2 39.1–49.6 | 0.401 0.367–0.437 | 0.283 0.248–0.322 | 1.025 0.958–1.091 |
|  | Optimised prompt | 65.0 61.4–68.3 | 66.4 61.0–71.3 | 63.6 59.0–68.2 | 64.6 59.4–69.5 | 0.516 0.471–0.563 | 0.532 0.487–0.575 | 0.640 0.583–0.700 |
| GPT-6.1 sol | Plain question | 84.9 82.2–87.4 | 82.4 78.3–86.2 | **87.4** 84.2–90.4 | **86.7** 83.1–90.0 | 0.912 0.887–0.935 | 0.919 0.899–0.938 | 0.269 0.225–0.317 |
|  | Optimised prompt | **85.4** 82.8–87.8 | **90.6** 87.7–93.3 | 80.1 76.4–83.8 | 82.0 78.2–85.5 | **0.922** 0.896–0.945 | **0.936** 0.919–0.951 | 0.270 0.227–0.317 |
| GLM-5.3 | Optimised prompt | 81.9 79.0–84.5 | 86.5 82.8–89.9 | 77.3 73.5–81.2 | 79.2 75.1–83.0 | 0.796 0.754–0.839 | 0.819 0.783–0.853 | 0.324 0.279–0.373 |

**Supplementary Table 5:** Calibration of the decision model and the three language models. Each model with the optimised prompt, on the statements it answered: all 1,811 statements of Fig. 1c, and the two test halves alone. Confidence is the probability a model gives its own verdict; the calibration error is the mean, over a model’s verdicts, of the absolute difference between accuracy and mean confidence in the verdict’s confidence bin (Methods, section 7). The decision model’s error is given on the same statements as each language model’s; differences with 95% intervals from 2,000 resamples of papers.

| Model | Statements answered | Mean confidence | Accuracy (%) | Calibration error | Decision model, same statements | Difference |
|---|---|---|---|---|---|---|
| *All statements, 1,811* |  |  |  |  |  |  |
| Decision model | 1,811 | 0.85 | 86.1 | 0.012 | – | – |
| GPT-6.1 sol | 1,811 | 0.98 | 85.6 | 0.127 | 0.012 | +0.116 0.089 to 0.127 |
| GLM-5.3 | 1,700 | 0.92 | 89.8 | 0.035 | 0.015 | +0.021 −0.002 to 0.034 |
| Claude Opus 5.5 | 1,520 | 0.84 | 90.8 | 0.081 | 0.014 | +0.067 0.045 to 0.075 |
| *Test halves, 1,716* |  |  |  |  |  |  |
| Decision model | 1,716 | 0.85 | 86.5 | 0.014 | – | – |
| GPT-6.1 sol | 1,716 | 0.98 | 86.2 | 0.122 | 0.014 | +0.108 0.079 to 0.120 |
| GLM-5.3 | 1,613 | 0.92 | 90.3 | 0.029 | 0.019 | +0.010 −0.010 to 0.026 |
| Claude Opus 5.5 | 1,432 | 0.84 | 91.7 | 0.082 | 0.017 | +0.065 0.045 to 0.074 |

**Supplementary Table 6:**
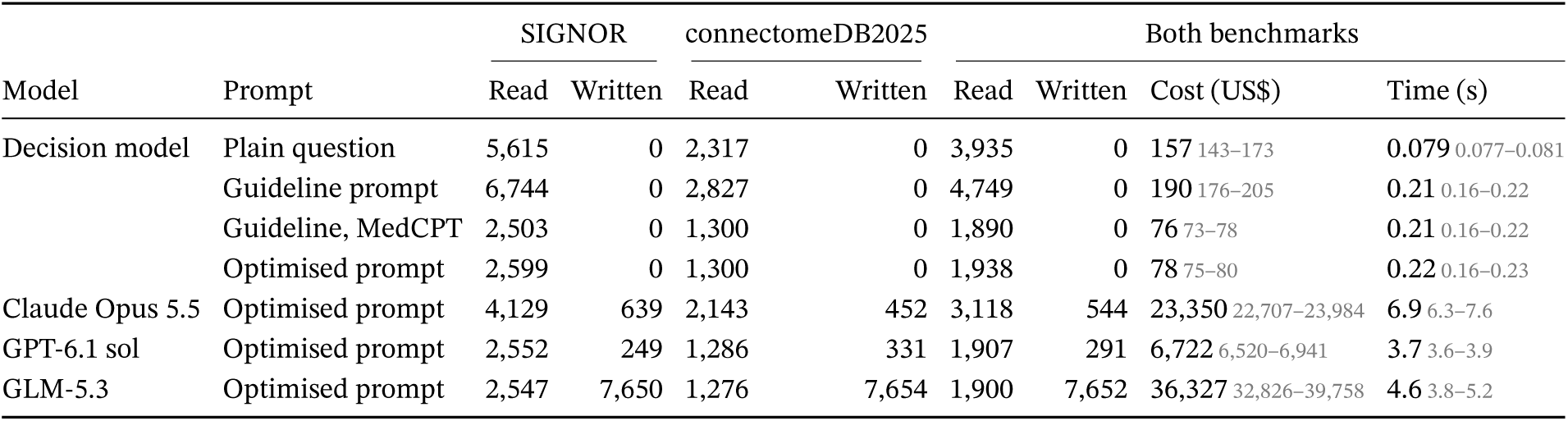
Tokens, cost, and time per statement on the test halves. Mean tokens read and written per statement (reasoning included); cost per million statements at list prices; and time, the median seconds per statement, one request at a time (Methods, section 8). In grey, 95% intervals from a bootstrap over papers. Tokens read count the whole request: question, rules, statement, title, abstract, and full text or passages.

|  |  | SIGNOR |  | connectomeDB2025 |  | Both benchmarks |  |  |  |
| Model | Prompt | Read | Written | Read | Written | Read | Written | Cost (US\$) | Time (s) |
|---|---|---|---|---|---|---|---|---|---|
| Decision model | Plain question | 5,615 | 0 | 2,317 | 0 | 3,935 | 0 | 157 143–173 | 0.079 0.077–0.081 |
|  | Guideline prompt | 6,744 | 0 | 2,827 | 0 | 4,749 | 0 | 190 176–205 | 0.21 0.16–0.22 |
|  | Guideline, MedCPT | 2,503 | 0 | 1,300 | 0 | 1,890 | 0 | 76 73–78 | 0.21 0.16–0.22 |
|  | Optimised prompt | 2,599 | 0 | 1,300 | 0 | 1,938 | 0 | 78 75–80 | 0.22 0.16–0.23 |
| Claude Opus 5.5 | Optimised prompt | 4,129 | 639 | 2,143 | 452 | 3,118 | 544 | 23,350 22,707–23,984 | 6.9 6.3–7.6 |
| GPT-6.1 sol | Optimised prompt | 2,552 | 249 | 1,286 | 331 | 1,907 | 291 | 6,722 6,520–6,941 | 3.7 3.6–3.9 |
| GLM-5.3 | Optimised prompt | 2,547 | 7,650 | 1,276 | 7,654 | 1,900 | 7,652 | 36,327 32,826–39,758 | 4.6 3.8–5.2 |

**Supplementary Table 7:** The decision model’s prompts on the ProClaim-eval SIGNOR statements, by kind of statement. Statements judged correctly, number and share, with the 95% interval of the share, from a bootstrap over papers, in grey. SIGNOR record: the statement as SIGNOR records it; reversed sign: the same statement with the opposite effect. Rejecting every statement scores 61.1%.

|  | True statements |  |  | False statements |  |  |
| Correct, number (%) | SIGNOR record (*n* = 34) | Reversed sign (*n* = 3) | All true (*n* = 37) | SIGNOR record (*n* = 26) | Reversed sign (*n* = 32) | All (*n* = 95) |
|---|---|---|---|---|---|---|
| Plain question | 12 (35.3) 20.6–50.0 | 1 (33.3) | 13 (35.1) 21.6–51.4 | 24 (92.3) 80.8–100.0 | 31 (96.9) 90.6–100.0 | 68 (71.6) 63.5–79.1 |
| Guideline prompt | 18 (52.9) 35.3–70.6 | 1 (33.3) | 19 (51.4) 35.1–67.6 | 23 (88.5) 72.7–100.0 | 30 (93.8) 84.4–100.0 | 72 (75.8) 67.0–84.0 |
| Guideline, MedCPT | 18 (52.9) 35.3–70.6 | 1 (33.3) | 19 (51.4) 35.1–67.6 | 23 (88.5) 72.7–100.0 | 30 (93.8) 84.4–100.0 | 72 (75.8) 67.0–84.0 |
| Optimised prompt | 20 (58.8) 44.1–76.5 | 1 (33.3) | 21 (56.8) 40.5–73.0 | 24 (92.3) 80.8–100.0 | 30 (93.8) 84.4–100.0 | 75 (78.9) 70.5–86.8 |

**Supplementary Table 8:** Fixes tested by the self-improvement loop. Accuracy on training folds 4–5 before and after each fix, and their difference with its 95% interval from a bootstrap over papers, in grey; a fix was kept when the one-sided 95% lower bound of its gain was above zero. Each SIGNOR fix after the first was tested on top of the one kept. The second connectomeDB2025 fix was also run on the test half (Supplementary Note 7). Supplementary Note 7 gives the true binding statements accepted before and after the kept fix.

| Fix | Kind | Before (%) | After (%) | Difference (points) | Lower bound | Kept |
|---|---|---|---|---|---|---|
| **SIGNOR** |  |  |  |  |  |  |
| A binding is recorded with the effect implied by the role the paper gives it | sentence | 87.4 | 91.6 | +4.2 2.3–6.1 | +2.5 | yes |
| A modification is recorded with the effect the paper attributes to it | sentence | 91.6 | 92.1 | +0.4 −0.4–1.3 | −0.2 | no |
| Names of the two proteins found in the paper (HGNC) | code | 91.6 | 91.4 | −0.2 −2.3–1.9 | −1.9 | no |
| Binding is mutual: the target binding the regulator, or both in one complex, counts | sentence | 91.6 | 91.4 | −0.2 −1.0–0.4 | −0.8 | no |
| **connectomeDB2025** |  |  |  |  |  |  |
| Names of the two genes found in the paper (HGNC, UniProt) | code | 83.8 | 82.8 | −1.0 −2.7–0.5 | −2.5 | no |
| An effect that needs the receptor does not show that the pair binds | sentence | 83.8 | 84.2 | +0.5 −2.3–3.9 | −2.0 | no |
| An integrin named by its heterodimer counts for both subunits | sentence | 83.8 | 82.8 | −1.0 −2.7–0.5 | −2.5 | no |

**Supplementary Table 9:** Accuracy by availability of an open-access full text. Test halves, optimised prompt; the two groups are different papers. In grey, 95% intervals from a bootstrap over papers.

|  | Paper with an open-access full text |  |  | Other papers |  |  |  |
| Model | Statements | Unanswered | Accuracy (%) | Statements | Unanswered | Accuracy (%) | Difference (points) |
|---|---|---|---|---|---|---|---|
| **SIGNOR** |  |  |  |  |  |  |  |
| Decision model | 370 | 0 | 91.6 88.6–94.1 | 472 | 0 | 86.2 83.3–89.2 | +5.4 1.2–9.4 |
| Claude Opus 5.5 | 370 | 45 | 85.7 81.1–89.7 | 472 | 21 | 90.7 87.7–93.2 | −5.0 −10.3–−0.3 |
| GPT-6.1 sol | 370 | 0 | 89.5 86.5–92.2 | 472 | 0 | 85.4 82.4–88.1 | +4.1 −0.1–8.4 |
| GLM-5.3 | 370 | 12 | 89.7 86.8–92.7 | 472 | 32 | 86.7 83.9–89.4 | +3.1 −1.1–7.2 |
| **connectomeDB2025** |  |  |  |  |  |  |  |
| Decision model | 144 | 0 | 84.7 78.0–90.6 | 730 | 0 | 84.5 81.8–87.1 | +0.2 −7.2–6.6 |
| Claude Opus 5.5 | 144 | 42 | 60.4 50.0–69.5 | 730 | 176 | 65.9 62.2–69.5 | −5.5 −15.7–4.6 |
| GPT-6.1 sol | 144 | 0 | 82.6 75.6–88.7 | 730 | 0 | 85.9 83.2–88.5 | −3.3 −10.8–3.8 |
| GLM-5.3 | 144 | 5 | 86.1 80.0–91.4 | 730 | 54 | 81.1 78.2–84.1 | +5.0 −1.9–11.6 |

**Supplementary Table 10:** Error categories the decision model named for the INDRA sentences it rejected. PLN and the ten sampled genes: the sentences the decision model checked (at most 10 text-mined sentences per interaction), the number it rejected (P(accept) below 0.5) and, for each of INDRA’s curation error categories, the share of the rejected sentences for which the decision model named it (Methods, section 9.2); None named, the decision model named no category. The categories were not checked by a person.

|  | PLN | HOXA1 | UCP3 | AQP4 | PCK2 | MMP7 | NKX6-1 | JAK3 | CXCL16 | FOXC2 | IL31 | All |
|---|---|---|---|---|---|---|---|---|---|---|---|---|
| Sentences | 4,725 | 940 | 1,659 | 4,636 | 2,430 | 4,949 | 538 | 3,686 | 2,205 | 2,666 | 1,524 | 29,958 |
| Rejected | 3,741 | 414 | 958 | 3,168 | 1,649 | 2,615 | 245 | 1,833 | 1,102 | 1,578 | 730 | 18,033 |
| *Share of the rejected sentences (%)* |  |  |  |  |  |  |  |  |  |  |  |  |
| Grounding | 64 | 22 | 26 | 27 | 36 | 30 | 14 | 16 | 25 | 57 | 29 | 37 |
| No relation | 14 | 28 | 25 | 18 | 22 | 23 | 28 | 31 | 23 | 14 | 24 | 21 |
| Polarity | 2 | 15 | 10 | 16 | 15 | 11 | 14 | 14 | 11 | 9 | 8 | 11 |
| Activity vs. amount | 1 | 7 | 16 | 13 | 9 | 9 | 19 | 3 | 14 | 4 | 7 | 8 |
| Wrong relation | 5 | 5 | 4 | 6 | 6 | 12 | 2 | 10 | 7 | 4 | 6 | 7 |
| Hypothesis | 2 | 7 | 7 | 7 | 3 | 3 | 7 | 4 | 5 | 3 | 5 | 4 |
| Negative result | 2 | 3 | 4 | 2 | 2 | 2 | 4 | 7 | 3 | 1 | 5 | 3 |
| Agent conditions | <1 | 1 | <1 | 1 | 1 | 1 | 0 | 2 | 1 | <1 | <1 | 1 |
| Modification site | 1 | 0 | 0 | 0 | <1 | 0 | 0 | <1 | 0 | 0 | 0 | <1 |
| Entity boundaries | 0 | 0 | <1 | <1 | 0 | <1 | 0 | <1 | 0 | 0 | <1 | <1 |
| Other | 1 | <1 | 0 | <1 | 0 | <1 | 0 | <1 | <1 | <1 | <1 | <1 |
| None named | 7 | 12 | 8 | 10 | 6 | 8 | 10 | 13 | 11 | 7 | 16 | 9 |

**Supplementary Table 11:** Excluded SIGNOR records by reason for exclusion. The decision model with the optimised prompt; the true statements and decoys of the test half are given for reference. The reasons are those of Methods, section 1.1; the last group holds the records that the decoy writer judged unsupported. In grey, 95% intervals from a bootstrap over papers.

| Group | Records | Mean P(supported) | Accepted (%) |
|---|---|---|---|
| True statements, test half | 421 | 0.75 0.73–0.77 | 83.1 79.6–86.5 |
| Excluded records, all | 886 | 0.37 0.33–0.40 | 36.3 30.6–42.2 |
| Evidence not found in the text | 358 | 0.23 0.18–0.29 | 19.8 12.1–29.5 |
| A protein not named in the text | 380 | 0.52 0.46–0.56 | 56.3 46.2–65.1 |
| Conflict with the text | 87 | 0.30 0.23–0.37 | 25.3 15.9–35.2 |
| Flagged while writing the decoy | 61 | 0.31 0.25–0.38 | 24.6 13.1–34.4 |
| Decoys, test half | 421 | 0.13 0.12–0.15 | 5.9 3.8–8.1 |

